# Genomic epidemiology of Tomato spotted wilt virus in North Carolina reveals frequent reassortment, limited host adaptation and a rapid segment-specific expansion

**DOI:** 10.64898/2026.12.23.776376

**Authors:** Xuechun ‘May’ Wang, David A Rasmussen

**Author notes:** Corresponding author: David A Rasmussen, Department of Entomology and Plant Pathology, North Carolina State University, Raleigh, NC 27606, United States.

## Abstract

Tomato spotted wilt virus (TSWV, *Orthotospovirus tomatomaculae*) is a devastating plant pathogen globally. TSWV is well-known for an exceptionally broad host range, capable of infecting more than 1,000 plant species. How such a generalist virus adapts to individual hosts and potential trade-offs between hosts while maintaining its broad host range is poorly understood. Here, we investigate the genomic epidemiology of TSWV in North Carolina using full genome deep sequencing of 109 TSWV isolates collected from multiple host species. Our results demonstrate that TSWV lineages exhibit distinct evolutionary trajectories across segments due to frequent reassortment. We estimate that individual lineages reassort on average once every 6.7 years. Genetic differentiation among lineages is mostly explained by geography rather than by host species and phylogeographic analysis suggests TSWV lineages move rapidly between hosts. Nevertheless, the frequency of many intrahost variants is strongly associated with particular host species, suggesting that viral populations adapt to host-specific selection pressures within hosts. Likewise, we find evidence for episodic diversifying selection acting on many sites across the genome, possibly in response to fluctuating host-specific selection pressures. Among these host-associated variants, four clade-defining amino acid variants on the small (S) RNA segment confer a large fitness advantage at the population level and have rapidly spread between lineages through reassortment. Collectively, our results suggest that while TSWV experiences antagonistic selection pressures between hosts, the virus moves rapidly enough between alternative hosts to prevent viral lineages from becoming highly adapted to specific hosts.

**Importance:** TSWV is a devastating plant virus that causes severe yield losses across diverse agricultural crops. In North Carolina, key crops including tomato, pepper, peanut and tobacco are highly susceptible to TSWV, resulting in recurring annual disease outbreaks. Moreover, TSWV has an exceptionally broad host range making it an ideal system to study how RNA viruses maintain and expand their host range. Here, we explore how reassortment and host-specific selection pressures shape the population genomics of TSWV in North Carolina. We conclude that while TSWV experiences antagonistic selection pressures between hosts, the virus moves rapidly enough between alternative hosts to prevent viral lineages from becoming highly adapted to any single host. These findings show how generalist viruses like TSWV evolve in the presence of fitness trade-offs between multiple hosts.

## Introduction

Tomato spotted wilt virus (TSWV, *Orthotospovirus tomatomaculae*; Family Tospoviridae, Order Elliovirales, Class Bunyaviricetes) is recognized one of the top ten devastating plant pathogens globally, capable of infecting more than 1,000 plant species (1). TSWV is exclusively transmitted from plant to plant by its insect vector, thrips (Order Thysanopter). Because thrips are highly generalist herbivores, individual TSWV lineages frequently transition between distantly-related host species. In North Carolina, the incidence of TSWV is persistently high year-around with frequent switching of hosts due to the seasonal availability of susceptible crop hosts (2) and the need to overwinter in alternative reservoir hosts such as weeds and ornamental species (2–5). While these ecological dynamics are expected to favor generalist viruses adapted to a broad range of hosts, little is known about how this unique combination of selection pressures shapes TSWV’s evolutionary dynamics.

As a segmented RNA virus, TSWV exhibits high mutation rates and has the potential to undergo reassortment. The genome of TSWV consists of small (S), medium (M), and large (L) segments. The S segment codes for a nonstructural silencing suppressor protein (NSs) in the viral sense, and for a nucleocapsid (N) protein in the viral complementary sense (6), while the M segment codes for a nonstructural movement protein (NSm) in the viral sense and glycoprotein precursors (G_N_ and G_C_) in the viral complementary sense (7). The L segment is negative-sense and codes for the viral RNA-dependent RNA polymerase (RdRp) (8). Previous phylogenetic analyses demonstrated that trees reconstructed from genes on the same genomic segment often share consistent phylogenetic relationships (9–12), whereas trees reconstructed from individual segments are often topologically discordant (13). Because reassortment involves the exchange of an entire genomic segment while recombination involves intra-segment sequence exchange, this segment-level phylogenetic discordance provides strong evidence that reassortment, rather than recombination, is the primary driver of horizontal genetic exchange in TSWV (13–15).

Reassortment serves as a key genetic mechanism allowing segmented viruses to adapt to novel hosts, overcome host resistance, and evolve highly virulent genotypes (16–18). Reassortment occurs during co-infection in the same host cell, and relies on the molecular compatibility and selective conditions of the host environment (16). Reassortment therefore occurs more often when there is a spatial-temporal overlap of genetically distinct lineages allowing for co-infections (19). Even if reassortment occurs, most reassortants have deleterious fitness effects and go rapidly extinct (16, 20). To become evolutionarily consequential, reassortment progeny must therefore have sufficiently high fitness to persist (19). However, reassortment rates and the adaptive fitness consequences underlying these reassortment events have rarely been studied in TSWV or other Bunyavirus (21).

While TSWV’s experimental host range is exceptionally broad, the evolutionary genetic mechanisms allowing it to maintain fitness across divergent hosts remain unresolved. Theoretically, adaptation to a novel host is expected to incur a fitness cost on alternative hosts, especially if antagonistic pleiotropy is common (22). However, there are several mechanisms by which generalist viruses may sustain their wide host range in the face of these trade-offs. First, cross-host fitness trade-offs may be weaker than predicted if viral populations have access to mutations with positive pleiotropic effects (23). Indeed, experimental serial passaging of a single TSWV strain on two alternative hosts demonstrated that mutations conferring cross-host fitness benefits arise frequently (24). Second, while individual lineages may be specialized on a narrower subset of hosts, a diverse assemblage of lineages with partially overlapping ranges may combine to give the appearance of a much broader host range at the viral species level (e.g. maize mosaic virus) (25). However, pervasive lineage specialization has not been observed in TSWV. Lastly, viral populations may adapt rapidly but transiently within individual hosts, possibly through the presence of low frequency variants below the consensus level (26). If viral populations frequently move between hosts, these transient adaptations may be reversed upon transfer to the next host, generating a signal of episodic diversifying selection. Overall, TSWV may be able to sustain its broad host range through any of these mechanisms, but the extent to which individual TSWV lineages are associated with or adapted to specific hosts remains poorly understood.

To address these questions, we extensively sampled TSWV across multiple host species and over multiple years to explore how reassortment and host-specific selection pressures shape the evolutionary dynamics of TSWV populations in North Carolina. The primary sampled crop hosts are tomato (*Solanum lycopersicum*), pepper (*Capsicum annuum*), tobacco (*Nicotiana tabacum*) and peanut (*Arachis hypogaea*), as well as weed and ornamental reservoirs. Based on whole-genome sequences for 109 isolates, we explore TSWV’s evolutionary dynamics using a variety of different phylogenetic, demographic and molecular evolutionary analyses. Our results suggest that TSWV undergoes frequent reassortment, allowing adaptive mutations to spread between lineages in a segment-specific manner. Further, while TSWV appears to experience antagonistic selection pressures between hosts, the virus moves rapidly enough between alternative hosts to prevent viral lineages from becoming highly adapted to specific hosts.

## Results

### Phylogenetic reconstruction reveals discordant segment histories

Time-calibrated Bayesian phylogenetic reconstructions of the three genomic segments show that TSWV isolates segregate into two major geographical lineages: a global clade and a NC clade (Figure 1). This geographic separation is well-supported across segments, with the exception of two isolates, TSWV-110 (collected from tomato in Orange county, NC) and TSWV-19 (collected from *Geranium* in Wake county, NC). These two isolates nest consistently within the global clade in both M and L segments, possibly due to independent introduction events. TSWV-NC isolates form a well-supported, distinct monophyletic group across all segment trees. Under the S segment MCC tree, two co-circulating subclades are observed, while the clade separation is not obviously observed in the M and L segments.

**Figure 1:**
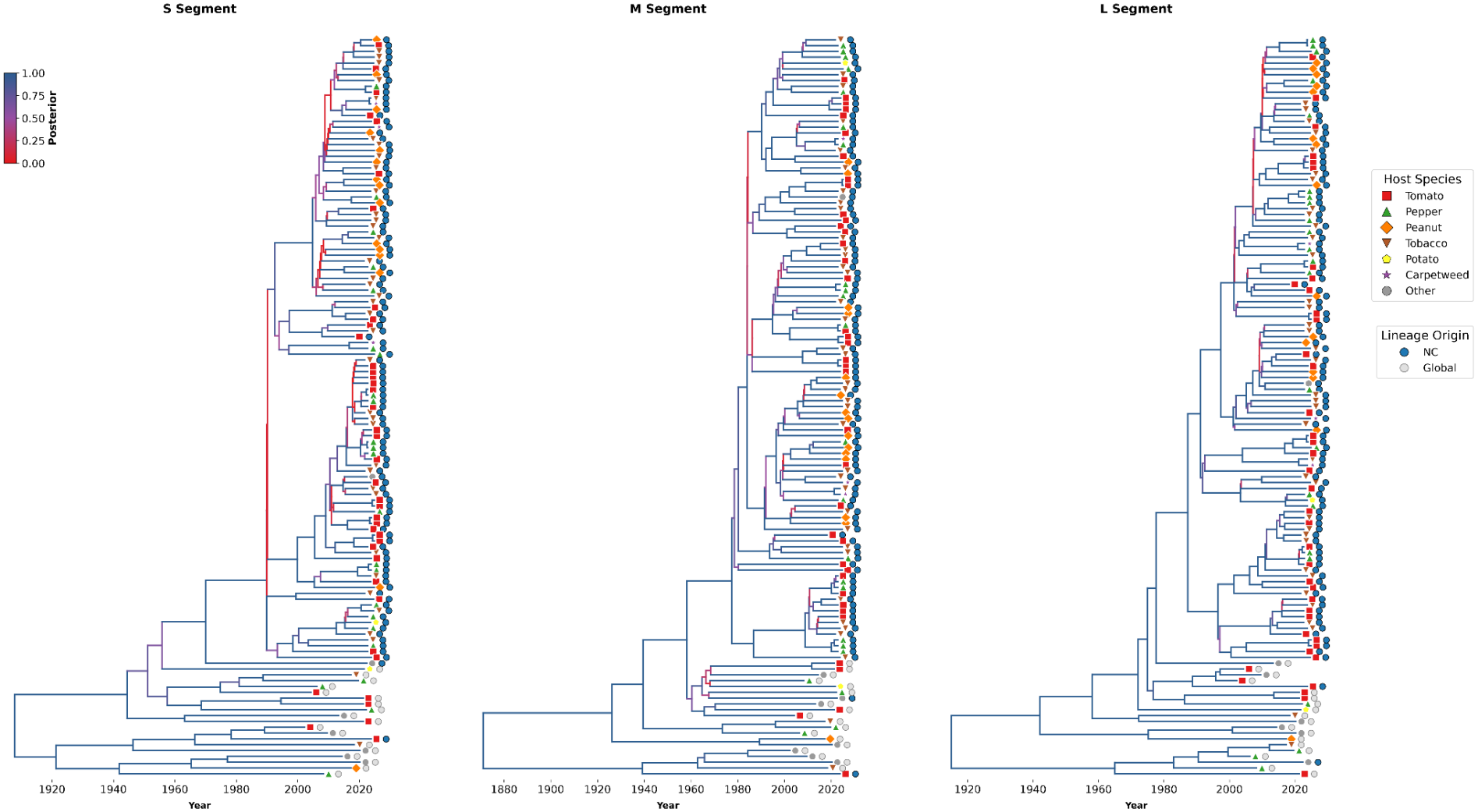
Time-calibrated maximum clade credibility (MCC) trees of each TSWV segment. MCC trees were reconstructed in BEAST 2. 18 representative global TSWV isolates are included for comparison (NCBI accession information in the supplementary table 5). Tip shapes represent the host plant species and geographic location of each isolate. Branches are colored by their Bayesian posterior support values.

The estimated time to the most recent common ancestor (tMRCA) of TSWV-NC isolates varies significantly across segments: the tMRCA for the M and L segments dates to ∼1975, at least 10 years prior to the tMRCA of the S segment (∼1985). The mean molecular clock rates for the S, M, and L segments in TSWV-NC lineages were estimated at 3.62 ✕ 10^−4^, 3.141 ✕ 10^−4^, 4.53 ✕ 10^−4^ substitutions/site/year, respectively. We further constructed lineage-through-time (LTT) plots for all TSWV-NC lineages highlighting the divergent coalescent histories across genomic segments (Supplementary figure 1). Specifically, parallel temporal patterns for the M and L segments indicate coordinated demographic expansion starting in the late 1980s. In contrast, the S segments exhibit much more recent common ancestry with a rapid burst of coalescent events after 2005, suggesting a recent, rapid expansion of S segment lineages.

MCC trees across the three segments show considerable phylogenetic discordance, suggesting extensive reassortment (Figure 1). However, the posterior support for the MCC topologies fluctuates considerably across each tree, attaining high support for several well-supported clades but very low support elsewhere. Low support values appear to be attributable to rapidly diversifying lineages where the exact branching order is difficult to establish. Phylogenetic discordance among segments is therefore not necessarily representative of the true extent of reassortment.

### Extensive reassortment reshuffles genetic ancestry across segments

To distinguish reassortment events from topological discordance due to phylogenetic error, we used an approach based on maximum agreement forests to identify discordant subtrees that differ in their location across segment trees and thus represent potential reassortment events (Supplementary Figure 2). We then tested whether each potential reassortment event is strongly supported by the sequence data (see Methods). Overall we identified a total of 99 unique potential reassortment events between all three segments with 87 potential events between S and M, 84 between M and L, and 87 between S and L. Of these, 73, 82 and 83 were found to be statistically well-supported by a likelihood ratio test (p ≤ 0.05), respectively. This suggests that most of the topological discordance between trees is attributable to reassortment with high confidence.

We also reconstructed reassortment networks using CoalRe to further quantify the extent of reassortment. The median number of reassortment events in the posterior sample of networks is 199 (95% HPD: 153 - 286). While this is nearly two-fold more than the 99 unique reassortment events identified by topological discordance above, many reassortment events identified by CoalRe have relatively low levels of posterior support with only 31 receiving greater than 0.5 posterior probability. The reassortment rate is estimated to be 0.15 per lineage per year (95% HPD: 0.12 - 0.19), suggesting that each lineage undergoes reassortment on average once every 6.67 year

The sampled reassortment networks are summarized as a maximum clade credibility (MCC) network for a representative subset of 40 isolates in Figure 2. We draw the network in the style of a “subway map” with parallel colored lines representing which segments each ancestral lineage contributed to its descendents. The summary network emphasizes how extensive reassortment has been, with most sampled isolates having undergone multiple reassortment events in their recent history. The summary network also reveals an interesting segment-specific pattern. Relative to the L segment, most sampled isolates have inherited their M segment from deeper ancestral lineages while inheriting their S segment more recently through reassortment. This pattern is clearly seen in the segment-specific lineage-through-time plot shown below the summary network. Overall, both analyses suggest reassortment has extensively transferred segments between TSWV lineages, with nearly every sampled lineage being the product of multiple reassortment events in the recent past.

**Figure 2:**
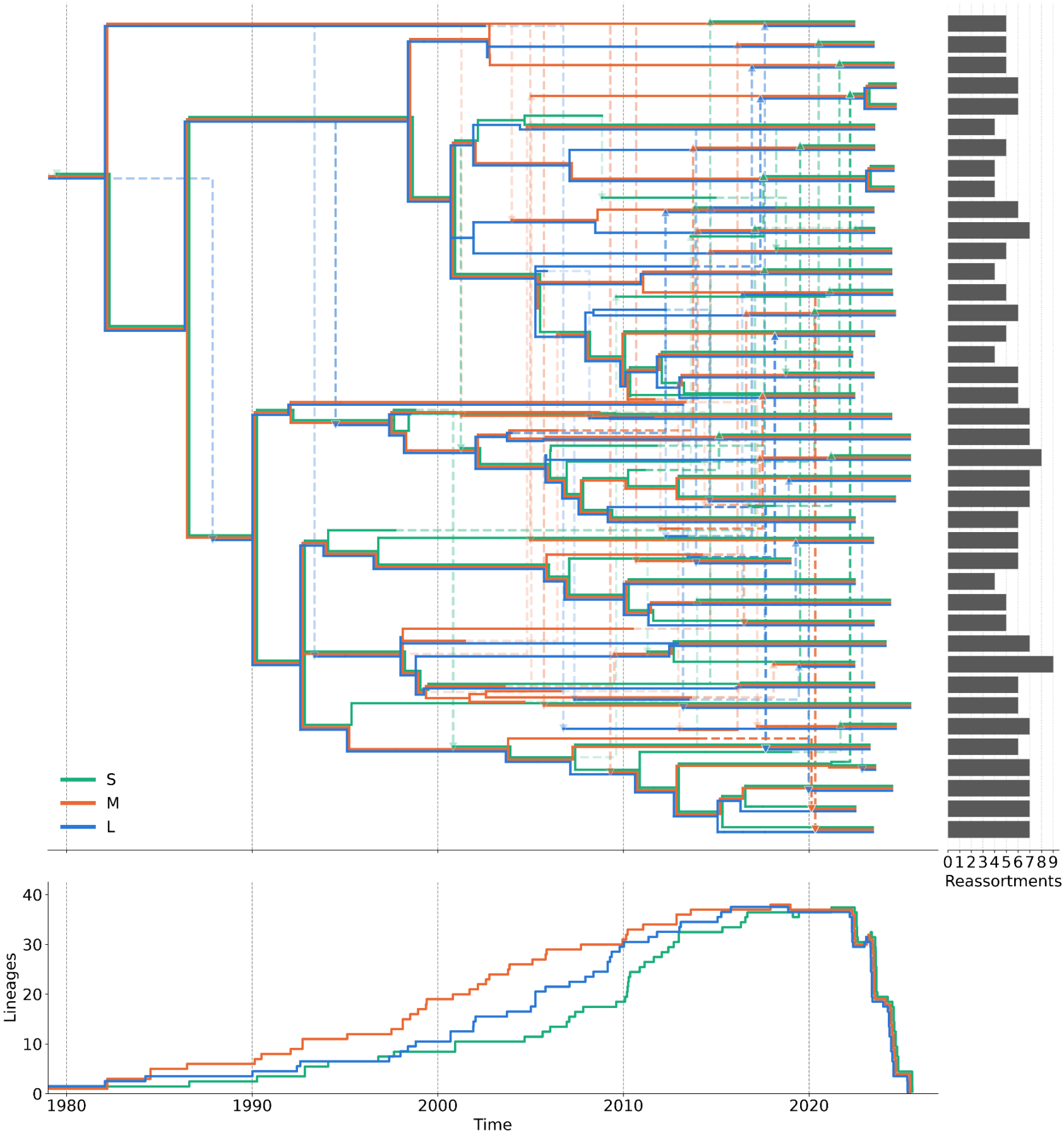
Posterior summary of the reconstructed reassortment network. The maximum clade credibility (MCC) reassortment network reconstructed by CoalRe for 40 representative sampled isolates. Parallel colored lines represent which segments each ancestral lineage contributed to its descendents. Vertical dashed lines represent the movement of segments through reassortment events, with the line drawn from the minor parent (contributing one segment) to the major parent (contributing two segments). The opacity of the reassortment events scale with their posterior probability. The bar plot to the right shows the cumulative number of reassortment events that have occurred along the path from the root to each sampled tip. The lineage-through-time (LTT) plot below shows the number of lineages carrying each segment. A lineage is only counted as carrying a given segment if that segment was ancestral to (i.e. inherited by) a sampled isolate.

### Population structure is explained by geography rather than host species

To explore whether TSWV genetic variation is structured by hosts or geography, we performed a PCA on the pairwise genetic distances between all isolates (Supplementary figure 3). The PCA reveals some clustering of isolates by host species, but isolates appear to cluster more strongly by geographic subregions within NC than by host. A PERMANOVA analysis further shows that geography explains more variance in the genetic distances between isolates than host species (Supplementary figure 3). Once geography is accounted for, host species explain only ∼2.6% of the variance. Geography and host species together explain less than 20% of the total variation. The lack of strong clustering by host or geographic regions across all segments implies that TSWV moves rapidly between different hosts and regions without forming isolated, specialized subpopulations.

To more precisely quantify movement between host species, we inferred migration rates between host species under a structured coalescent model using MASCOT. Viral lineages migrate between the major sampled crop hosts at uniformly high rates (Figure 3). However, migration rates are consistently highest from other hosts representing reservoir hosts into the major crop hosts. This reservoir population is also estimated to have a large effective population size. This is consistent with TSWV’s described epidemiology, where large reservoirs of weeds and other non-crop hosts enable the virus to overwinter locally and then spillover into crop hosts during the growing season (5).

**Figure 3:**
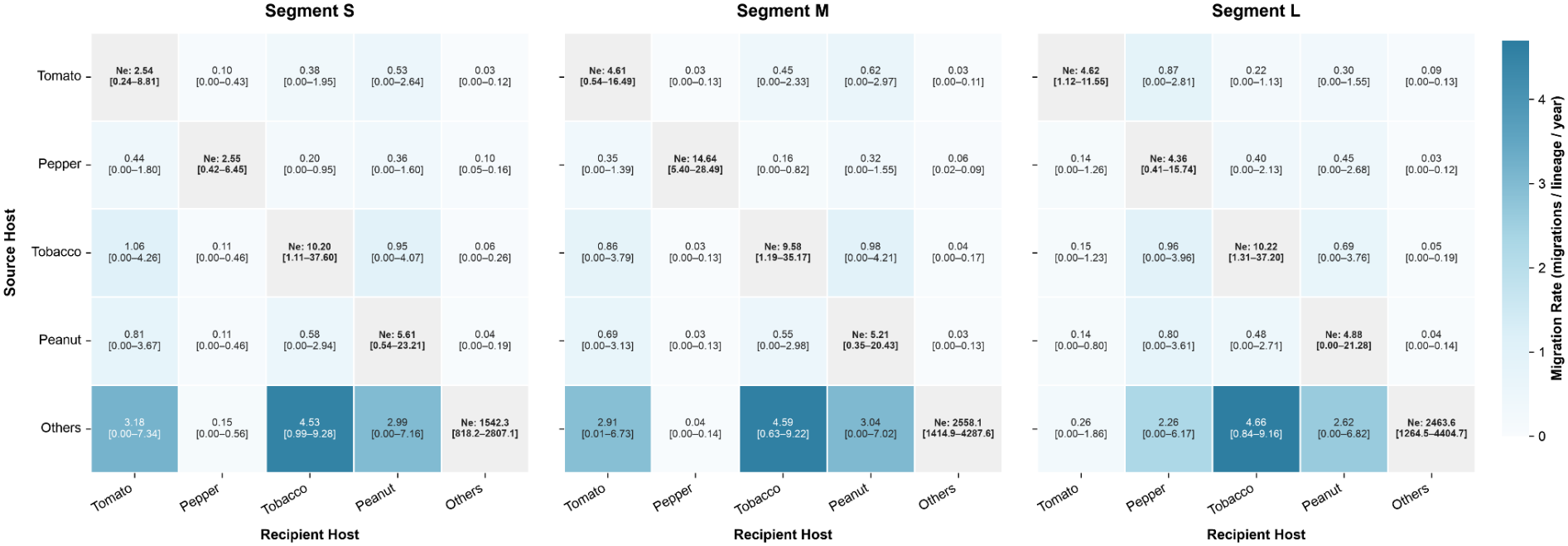
Inferred migration rates between host species. Asymmetric migration rates were estimated under a structured coalescent model using MASCOT. Migration rates are reported in forward time from the source to the recipient hosts. The ‘Others’ category reflects crop and non-crop host reservoir species including weeds and ornamentals. Posterior median migration rates, 95% HPD intervals and effective population sizes *N_e_* are shown in the heatmap.

### Several intrahost variants are strongly host-associated but weakly predict host species

Despite TSWV migrating rapidly between hosts, viral populations may nevertheless be responding to host-specific selection pressures within individual hosts through changes in variant frequencies below the consensus level. Therefore, we applied Firth-penalized multinomial logistic regression to explore whether the frequencies of intrahost single nucleotide variants and indels (insertions/deletions) are strongly associated with particular hosts. Here we focus only on amino acid variants, but host-associated synonymous variants are provided in Supplementary table 1. For both S and M segments, AAVs strongly associated with peanut are strongly depleted in tomato (Figure 4). Similarly, although less pronounced, AAVs strongly associated with tobacco are rarely observed in tomato. In contrast, intrahost AAV frequencies are broadly comparable between pepper and tomato. Overall, the L segment has the fewest host-associated AAVs.

**Figure 4:**
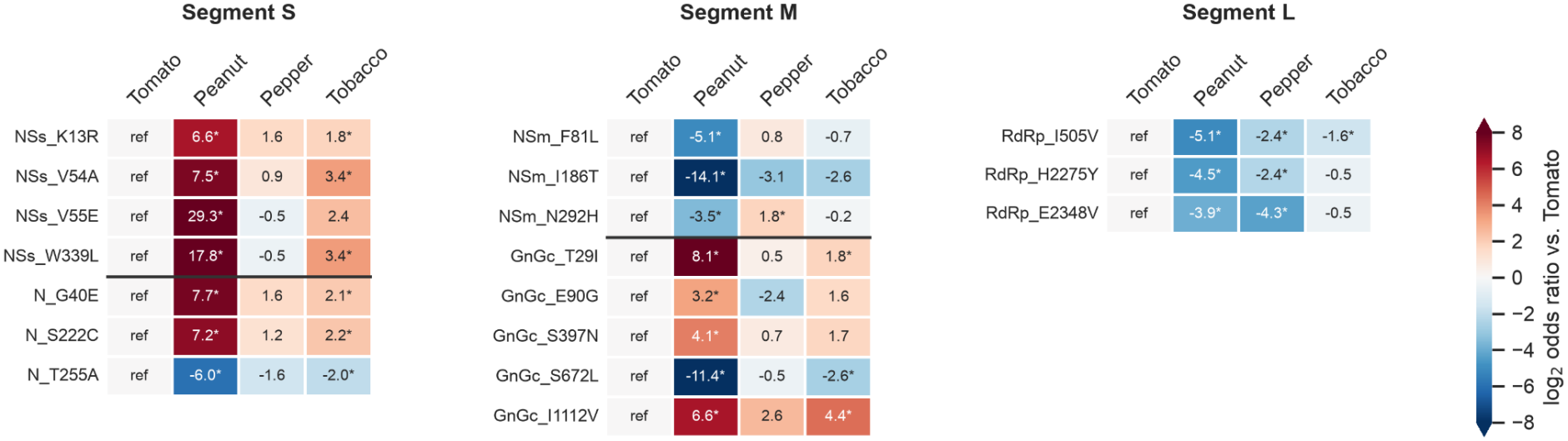
Host-associated intrahost amino acid variants (AAVs). The heatmaps show the log_2_ odds ratio of a variant occurring in a given host based on their within-host frequencies. Only significantly host-associated variants are shown. Firth-penalized multinomial regression analysis was originally performed on the SNVs in the minority sequences across tomato, pepper, peanut and tobacco hosts. Color intensity indicates the log_2_-transformed odds ratio of the host given the variant frequency. Asterisks denote significant host associations with a p-value below 0.05.

The analysis also identified 4 indels out of 283 recurrent indels that are significantly host-associated, all within the NSs and RdRp coding regions (Supplementary table 2). In the NSs region, two alternate 11-nt insertions at nucleotide position 700 are strongly host-associated. At this position, an 11-nt insertion (+AAGCGTTTGTCA) is enriched in peanut isolates but found at low frequencies in Solanaceous hosts. Conversely, an alternative 11-nt insertion (+AAGCTTTTGTCA) is absent in peanut hosts but present at low frequencies in Solanaceous hosts. At site 1718 in the RdRp coding region, a single nucleotide +A insertion is significantly enriched in pepper, but strongly depleted in peanut and tobacco hosts.

We further asked whether the frequency of all observed intrahost variants, when considered together, can predict the host species each isolate was sampled from. Host species were predicted using a penalized multinomial logistic regression model trained by cross-validation with samples split between a training and a test set. Considered jointly, intrahost variant frequencies predict the host species only modestly better than a naive predictor that always guesses the most common host (tobacco). On samples withheld from training, the trained model only predicts the correct host 42% of the time, whereas the naive predictor is correct 34% of the time. Thus, while individual variants differ significantly in frequency across hosts, intrahost variant frequencies are a relatively weak predictor of host species, suggestive of limited within-host adaptation.

### Episodic diversifying selection is detected across the TSWV genome

The presence of multiple host-associated variants across the genome suggests that viral lineages may experience fluctuating selection pressures as they move between alternate hosts. We therefore used MEME, which allows selection pressures to vary across lineages, to test for sites under episodic diversifying selection. Our MEME analysis identifies 38 codon sites under episodic selection (Figure 5 and Supplementary figure 4). The highest density of sites under episodic selection is observed in RdRp and GnGc. Within RdRp, sites under episodic selection are clustered directly within the functional domains including the endonuclease (cap-snatching domain), linker, PA-C like, ɑ-ribbon, and thumb-ring domains. In GnGc, episodic selection is absent from the N-terminal (NTD), the pincer (PD) and the C-terminal domains (CTD) of Gn, but localized primarily in the Gc ectodomain. In NSm and N, only three sites (NSm 122, NSm 172 and N40) show signals of episodic selection (Supplementary figure 4). Among the host-associated variants, only G40E in the nucleocapsid protein and S672L in the GnGc protein occur within codons also showing evidence for being under episodic selection. Episodic selection at these codons therefore likely reflects host-specific selection pressures acting on these sites.

**Figure 5:**
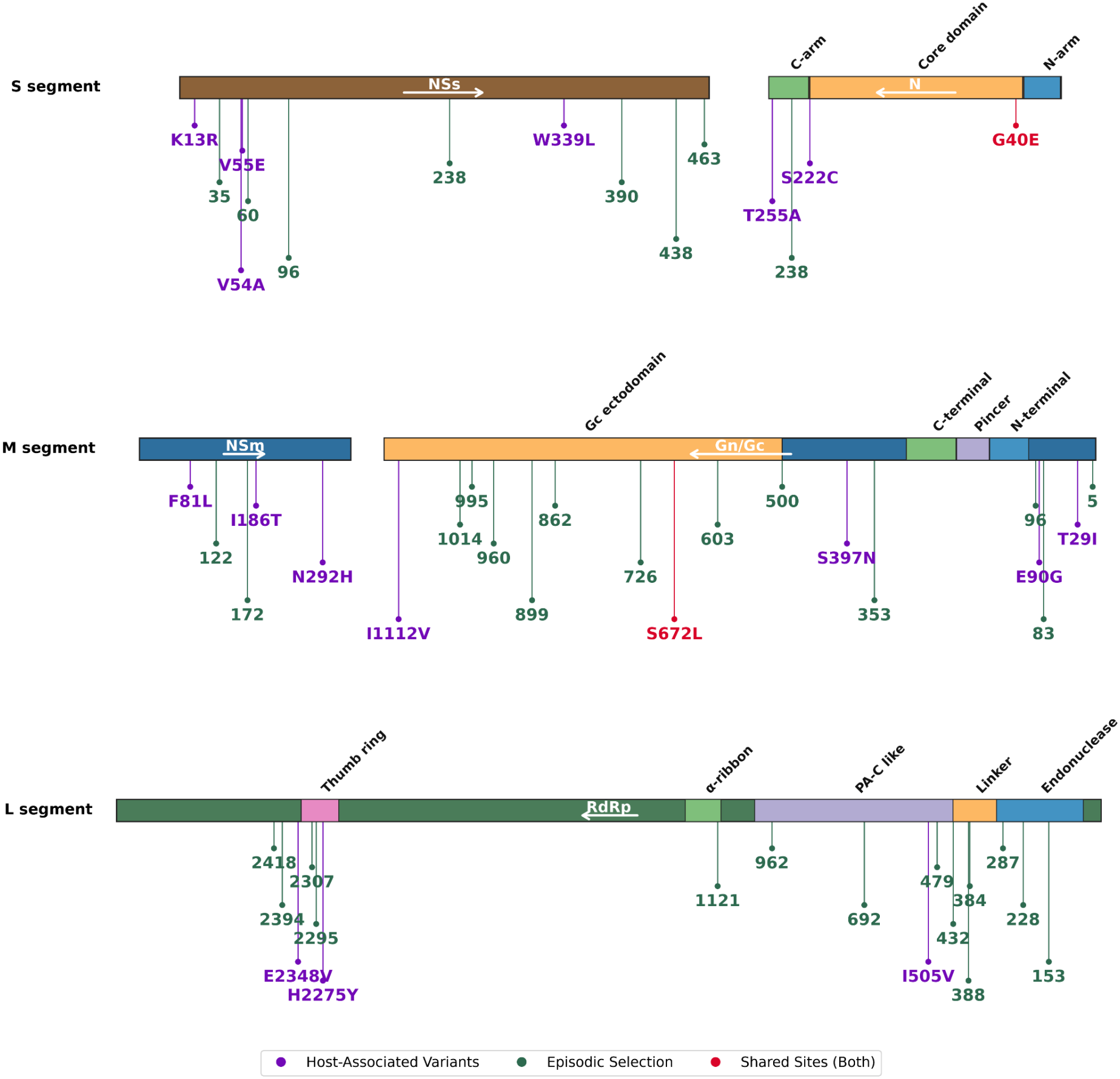
Distribution of episodic selection sites and host-associated minority amino acid variants (AAV) across the TSWV genome. Linear genomic map illustrating the relative positions of significant host-associated AAVs in each coding region and codons undergoing episodic diversifying selection identified via Mixed Effects Model of Evolution (MEME). Functional domains are annotated according to (27, 28). The codons identified by MEME reflect relative amino acid coordinates within each gene, while the positions of host-associated AAVs are presented relative to the TSWV-TF2-modified reference genome.

### Amino acid variants demarcate major subclades within segment trees

Several amino acid variants (AAVs) are strongly associated with major subclades within each segment tree (Supplementary figure 5). In the S segment, we found several host-associated AAVs corresponding to two co-circulating subclades, hereafter referred to as the S-α and S-β clades (Figure 6). S222C in N is strongly associated with the S-α clade. Meanwhile, substitutions R13K in NSs as well as E40G and T255A in N are nearly fixed in the more recently emerged S-β clade. In the M segment, S277L in Nsm predominates in TSWV-NC isolates, whereas the F96L in GnGc is largely absent from the TSWV-NC isolates. The *Sw-5b* resistance breaking variant NSm D122G is restricted to a small subclade of TSWV-NC lineages sampled from tomato and pepper hosts in the Western Piedmont region of NC. In the L segment, E545G and K961R in RdRp appear frequently in more recently sampled lineages, whereas I1145M is restricted to older ancestral lineages.

**Figure 6:**
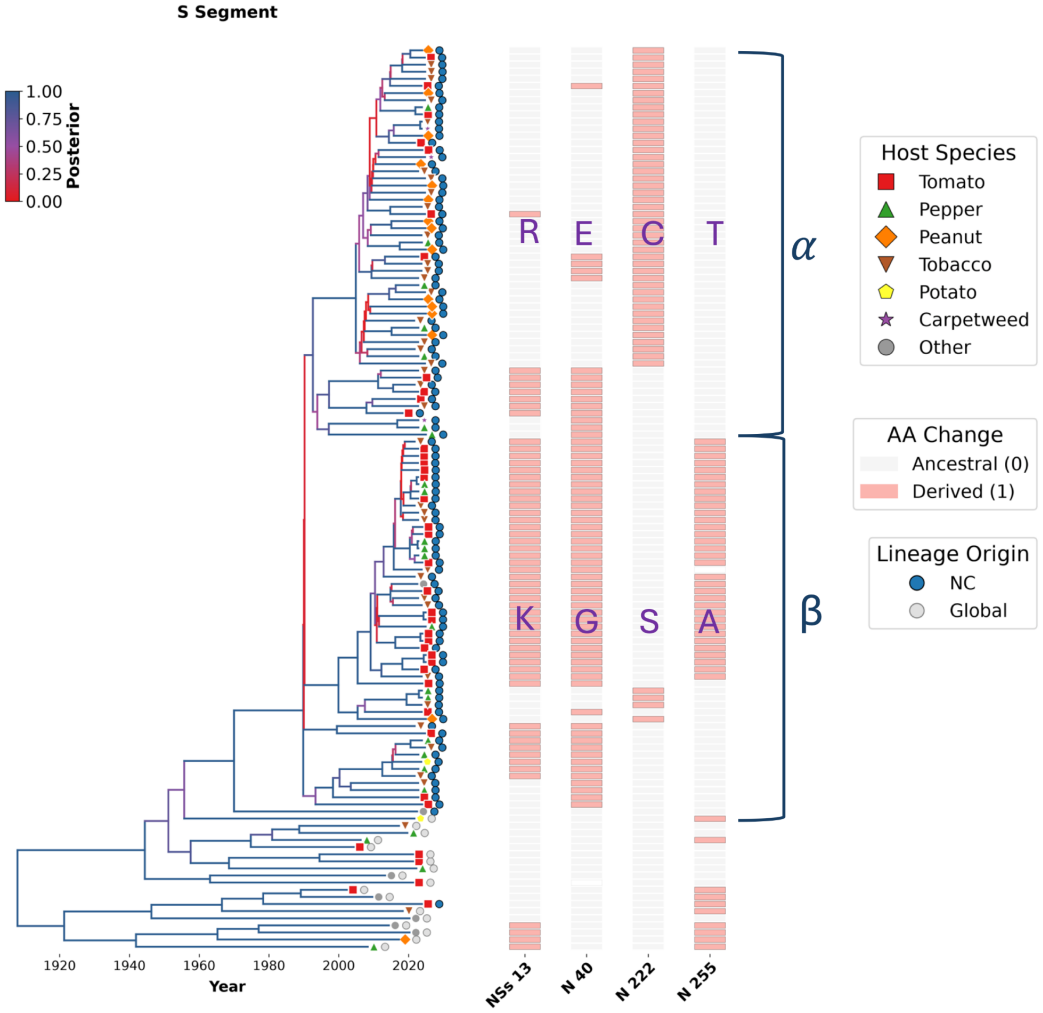
Distribution of significant amino acid variants across the S segment phylogeny. The feature matrix is aligned with the tree to show the presence or absence of α and β clade-defining mutations in the sampled tips. Tip shapes represent the host plant species and geographical origin of each lineage. Branches are colored by their Bayesian posterior support. Ancestral and derived alleles are distinguished by color in each column.

### S segment clade expansions are driven by AAVs conferring significant fitness benefits

Of all the variants we considered, only N E40G shows evidence of being strongly host-associated and occurring within a codon under episodic diversifying selection. The S segment MCC phylogeny also shows that E40G is one of a few clade-defining mutations present in the rapidly expanding S-β lineage. Moreover, E40G appears to have been horizontally transferred among lineages multiple times in the recent past due to reassortment (Supplementary figure 7). We therefore sought to estimate the fitness effect of E40G based on the population-level growth rate of lineages with and without this variant using a phylodynamic multi-type birth-death (see Methods). To account for the potential fitness effects of other variants in the same genetic background, we considered the fitness effects of NSs R13K and N T255A, both of which are tightly linked to E40G in the S-β clade. We likewise considered the fitness effect of N S222C since it is the single clade-defining AAV in the competing S-α clade. Fitness effects are estimated as multiplicative effects such that neutral mutations have an effect of 1.0 while beneficial and deleterious effects have effects above or below one, respectively.

We estimated that E40G confers a substantial fitness benefit with a posterior median effect of 1.17 (95% HPD: 1.08 - 1.27) (Supplementary figure 6). The linked S-β variants also confer substantial fitness benefits: NSs R13K has a median effect of 1.27 (95% HPD: 1.17 - 1.38) and N T255A has a median effect of 1.17 (95% HPD: 1.09 - 1.26). Given these multiplicative effects, the total fitness benefit of triple mutant S-β lineages is ∼1.72. The S-α variant N S222C is also estimated to have a large beneficial effect of 1.59 (95% HPD: 1.45 - 1.79), suggesting that the single mutant S222C S-α lineages and triple mutant R13K+E40G+T255A S-β lineages (accumulated fitness effects ∼1.72) have both significantly but independently increased their population-level fitness through two alternative mutational pathways.

## Discussion

Our population genomic analysis provides several key insights into the evolutionary dynamics of TSWV. First, reassortment reshuffles genomic segments between lineages to a much greater extent than previously appreciated. State-of-the-art methods for reconstructing reassortment networks revealed that every isolate we sampled had likely undergone multiple reassortment events in its recent past. Second, our phylogeographic analysis revealed that viral lineages move rapidly between alternative crop hosts and there is little genetic differentiation among isolates sampled from different hosts. Nevertheless, we found evidence for host-specific selection pressures acting on variants within individual hosts with several host-associated variants present at high frequencies within Solanaceous hosts but nearly absent in peanuts and vice-a-versa. Third, multiple codon positions across the TSWV genome appear to be under episodic diversifying selection, possibly in response to antagonistic selection pressures between hosts. Moreover, several amino acid variants on the S segment have substantial fitness benefits and provide a plausible explanation for the recent and rapid expansion of the two S-specific clades carrying these mutations.

Our time-calibrated phylogenetic analysis suggests an evolutionary and demographic history consistent with previous phylogenetic analyses of TSWV. Our NC isolates, along with all other American isolates, consistently fall within a monophyletic clade separate from European and Asian clades across all segments (11, 29, 30). Within the American clade, the vast majority of NC isolates form another monophyletic clade. Within NC, lineages underwent a rapid expansion starting in the late 1980s, coincident with the global reemergence of TSWV (31). The lack of intermixing between NC isolates and other global or American isolates suggests a large, endemic population of TSWV has evolved locally in NC since the 1980s with limited imports and exports. However, the ancestry of NC isolates varies substantially by segment. Most sampled isolates acquired their M and L segments from ancestors tracing back to the 1980s or 90s. Meanwhile, most sampled isolates have more recently acquired their S segment through multiple independent reassortment events. The unique demographic history of the S segment can be explained by the rapid expansion of the co-circulating S-α and S-β subclades beginning in the late 20th century. We know of no previous reports of these two S-specific subclades.

The discordant phylogenetic and demographic histories across segments suggests extensive ressortment. Reassortment has long been recognized as a driver of genetic diversification in TSWV and other segmented viruses, helping them rapidly adapt to new hosts and overcome host immunity and resistance (9, 11, 13, 16, 32–35). While multiple previous phylogenetic studies of TSWV have found evidence for reassortment (9–12), our study is one of the first to quantify the rate at which TSWV lineages reassort in natural populations. We estimated a reassortment rate of 0.15 events per year (once every 6.7 years), placing TSWV at an intermediate rate compared to other segmented RNA viruses, such as the Oropouche virus (0.1 events per year) (21) and influenza A H5N1 (0.025 to 3.2 events per year) (36). In effect, this means that nearly every TSWV isolate we sampled has undergone reassortment multiple times in its recent history. While it is not clear that these reassortment events are necessarily adaptive, this high rate of reassortment has clearly allowed the two emerging S subclades to spread horizontally into alternative M and L genomic backgrounds.

While TSWV has a very broad host range, it remains unclear to what extent individual TSWV lineages are adapted to specific hosts. Our phylogeographic analysis suggests that TSWV lineages move rapidly between even distantly related hosts such as tomato and peanut. However, we emphasize that direct transmission between two crop species is probably rare, and that most transmission occurs through intermediate non-crop hosts—the large and mostly unsampled reservoir of perennial and winter annual species in which the virus must overwinter (5). Consistent with this view, we estimated the highest rate of migration between reservoir and crop hosts. Moreover, while isolates do cluster phylogenetically by host, the genetic structure of the NC TSWV population appears to be explained more by geography than by host species. Overall, this suggests that there is little genetic differentiation among TSWV isolates by host and that individual TSWV lineages maintain the ability to rapidly move between alternate hosts. Generalism therefore appears to be maintained at the level of individual viral lineages, not just at the species level.

Nevertheless, TSWV populations do appear to respond to host-specific selection pressures within individual hosts. The intrahost frequency of several variants differs markedly and consistently between host species, with several variants across the genome showing strong associations with individual hosts. In particular, several variants found at high frequencies in peanut are nearly absent in Solonacous hosts. This echoes earlier work demonstrating that changes in the frequency of minority variants below the level of the consensus sequence allows viruses to adapt to host-specific selection pressures (26, 37, 38). When combined with frequent movement between distantly related hosts, these host-specific selection pressures are expected to generate a pattern of episodic diversifying selection at the level of consensus sequences sampled from different hosts. Indeed, our analysis of selection pressures using MEME shows strong support for episodic diversifying selection at numerous codons across the genome. A subset of these sites experiencing episodic diversifying selection also harbor host-associated variants, providing further evidence for antagonistic selection pressures between hosts. However, not all sites identified to be under diversifying selection may be involved in adaptation to plant hosts. For example, TSWV may become locally adapted to different species or even different geographic populations of thrips vectors, which could likewise generate a similar signature of diversifying selection (39, 40).

We further investigated the rapid expansion of the S-α and S-β subclades by estimating the fitness effects of the major AAVs unique to each clade. The S-α subclade harbors one clade-defining mutation (N S222C), whereas the S-β subclade is characterized by three tightly linked mutations (NSs R13K, N E40G and N T255A). N E40G and N S222C have also been recently reported in TSWV isolates collected from Georgia and Alabama (41, 42), although in genetic backgrounds different from the NC isolates. Our phylodynamic estimates suggest that N S222C in S-α and the three mutants in S-β both substantially increased population-level fitness through alternative mutational pathways and likely explain the rapid expansion of these two subclades. The selective advantage of these AAVs is further supported by their horizontal spread between lineages by reassortment. N S222C together with two other N variants not seen in NC (N205T and I230T) has been shown to accelerate nucleocapsid protein aggregation within infected cells, suggesting a potential role in ribonucleoprotein complex assembly and thus viral replication (42, 43). However, additional functional work is required to determine exactly how these AAVs impact viral fitness and whether they are involved in host-specific adaptations.

Our analysis paints a clearer picture of how TSWV is able to maintain its broad host range in the face of apparent fitness trade-offs between hosts. While TSWV populations may experience host-specific selection pressures within individual hosts, viral lineages move frequently between alternative hosts. This frequent movement likely creates countervailing selection pressures against adaptation to specific hosts and likely explains the lack of genetic differentiation among host species. While we identified several variants that are strongly host-associated suggestive of antagonistic pleiotropy, variants under strongly antagonistic selection pressures may be the exception rather than the rule. Previous experimental evolution work in TSWV as well as a recent meta-analysis of mutational fitness effects across a wide range of viruses suggest that positive pleiotropy is at least as common as antagonistic pleiotropy (23, 24). Viral populations therefore generally have access to mutations that increase fitness across multiple hosts. This suggests that fitness trade-offs between alternative hosts may be rather weak and readily overcome through changes at a relatively small number of sites where antagonistic selection pressures are unavoidable. Nevertheless, much work remains to be done to understand how generalist viruses like TSWV are able to balance the competing demands of performing multiple essential processes (e.g. replication, movement, evasion of host defenses) across such a diverse assemblage of hosts.

## Materials and Methods

### 1) Sample collection and TSWV screening

From spring 2022 to summer 2025, plant leaf tissues displaying characteristic TSWV symptoms (wilting, necrosis, ringspot) were collected from tomato, pepper, tobacco and peanut fields across North Carolina (Figure 7). Sampling sites include seven agricultural research stations and eight commercial farmlands distributed across 25 counties (Figure 7 and supplementary table 4). TSWV screening was performed via double antibody sandwich-enzyme linked immunosorbent assay (DAS-ELISA) using a kit from Agdia, Inc. [catalog number PSA 39300, Agdia, Inc., Indiana, USA]. Several additional samples (n=19) were collected from plants identified as TSWV positive by the NC State Plant Disease and Insect Clinic from crops and ornamental species. In total, 194 TSWV-positive leaf samples collected from this survey, comprising tobacco (n=83), tomato (n=44), peanut (n=29), pepper (n=27), carpetweed (n=7), potato (n=2), *Geranium* (n=1), and *Ranunculus asiaticus* (n=1). Collection dates and geographical county locations were recorded for each sample (Supplementary table 4). Among them, 35 tobacco samples, 34 tomato samples, 19 pepper samples, 14 peanut samples, 6 samples from other hosts were selected for deep-sequencing.

**Figure 7:**
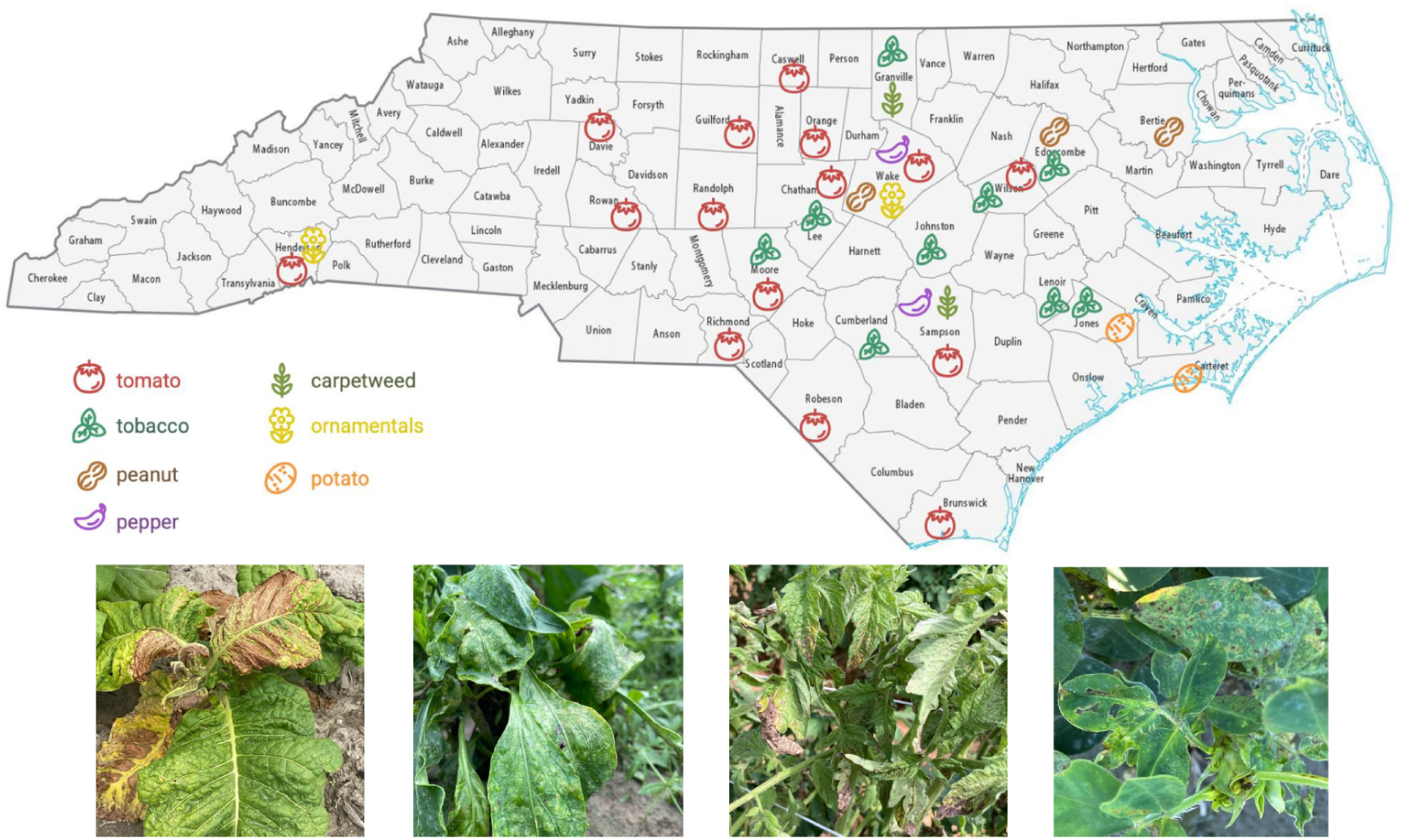
Locations and hosts sampled from 2022 to 2025 in North Carolina. Only TSWV positive hosts sampled for sequencing are indicated on this map. Bottom row shows TSWV infected tobacco, pepper, tomato and peanut plants exhibiting disease symptoms. Plant icons were generated using Napkins AI image generator.

### 2) Molecular preparations for amplicon sequencing

Total RNA was extracted and purified using the Direct-zol RNA miniprep kit (Zymo Research, Irvine, CA, USA). A subset of 108 high-quality samples was selected from the 194 TSWV-positive samples for whole-genome sequencing (Supplementary table 4). RNA quantity and purity were evaluated using a NanoDrop One UV-Vis spectrophotometer (Thermo Fisher Scientific, Waltham, MA, USA). Complementary DNA (cDNA) was synthesized using the First Strand cDNA Synthesis Kit with ProtoScript II Reverse Transcriptase (Catalog number: M0368, New England Biolabs, Ipswich, MA, USA) following the manufacturer’s instructions. Each 20 μl reverse transcription reaction contained: 2 μl total RNA (∼ 1 μg), 2 μl of 60 μM Random Primer Mix,1 μl of 10mM dNTP mix, 4 μl of 5X ProtoScript II RT Reaction buffer, 2 μl of 0.1M DTT, 0.2 μl of RNase inhibitor (40U/μl), 1 μl of ProtoScript II Reverse Transcriptase, 7.8 μl of nuclease-free water. The 20 μl reaction mix was incubated at 25 ℃ for 5 min, followed by reverse transcription at 42 ℃ for 60min, and enzyme inactivation at 65℃ for 20 min. cDNA quantity and quality were evaluated using a NanoDrop One UV-Vis spectrophotometer (Thermo Fisher Scientific, Waltham, MA, USA). To optimize subsequent PCR performance, 20 μl of resulting cDNAs were diluted half-fold by adding 40 μl of nuclease-free water.

Whole-genome sequencing of S, M, L segments of TSWV was performed using a multiplexed, tiled amplicon approach. A custom primer scheme (Supplementary table 5) was designed via PrimalScheme v3.0 (44) using the TSWV-TF2 isolate as the reference genome. Targeted amplicon lengths ranged from 250 to 500 bp, with a minimum overlap of 50 bp between adjacent amplicons. To prevent interference between overlapping primer pairs, alternating primers for each genomic segment were segregated into two primer pools (Pool 1 and Pool 2, Supplementary table 5), yielding six distinct primer pools (S1, S2, M1, M2, L1, L2). In silico heterodimer analysis was conducted to ensure all possible primer combinations maintained a ΔG value above −9.0 kcal/mol.

Multiplex high-throughput amplicon amplification followed an established protocol (45). Aliquoted 100μM primer pool stocks were diluted to 10 μM working concentrations with nuclease-free water. Multiplex PCRs were prepared in 25μl volumes per sample per primer pool containing: 5 μl of 5X Q5 reaction buffer, 0.5 μl of 10mM dNTPs, 0.25 μl of Q5 Hot Start High-Fidelity DNA polymerase, 4 μl of 10μM primer pool, 2.5 μl of cDNA, and 12.75μl of nuclease-free water.

Following amplification, 10 μl of PCR products from each of the six pools per sample were pooled together (total volume 60μl) and purified using the Monarch PCR & DNA cleanup kit (Catalog number: T1030, New England Biolabs, Ipswich, MA, USA). Purified amplicons were submitted to Azenta Life Sciences (Genewiz) Inc (South Plainfield, NJ, USA) for Next-Generation Whole-Genome Sequencing (WGS). Ten of the 108 samples were submitted twice to ensure sequencing reproducibility, while the remaining 98 samples were sequenced once. Raw paired-end FASTQ files were retrieved via the vendor portal with adapters pre-trimmed. Sequencing reads were generally of very high quality, with 97% of called bases achieving a Phred quality score ≧ Q30 (representing a base-calling accuracy ≧ 99.9%) and an average genomic coverage depth of 97% across all amplicons.

### 3) Bioinformatic pipelines for raw data processing

To ensure accurate read mapping and maintain strict open reading frames relative to global TSWV reference standards, an augmented reference (TSWV-TF2-modified) sequence based on the local NC reference isolate TF2 (TSWV-TF2-original) was constructed to resolve two structural modifications present in the original reference sequences but not typical of other NC isolates. First, a 5’ deletion in the NSm gene at positions 141-180 was removed by splicing in the global consensus sequence at these positions. Second, a 40bp insertion present in TF2 relative to global reference isolates (occuring after position 229 in the global references; position 189 in the TF2 original) was accommodated by inserting a 2bp gap to ensure all 3’ downstream regions remained in the correct reading frame.

Paired-end reads were mapped to TSWV-TF2-modified using BWA v.0.7. Then multiplex primer sequences were trimmed using iVar v.1.4.4 (46). Sequence alignments were sorted and indexed via SAMtools, and consensus nucleotide sequences for all 108 isolates were called using iVar. Sites that did not reach a minimum coverage depth of 10X and minimum quality score of 20 were excluded from the consensus. Across all 108 samples, the minimum consensus sequence coverage was maintained above 10^2^ reads, with an average depth profile of approximately 10^3^ reads per site.

To identify intrahost variants within the viral population of each sample, the primer-trimmed, sorted BAM files from the 108 NC isolates were processed through a minority variant calling pipeline using SAMtools and iVar. Sequence alignments were matched against the TSWV-TF2-modified reference. High confidence minority single-nucleotide variants (iSNVs) were isolated by enforcing an iVar minimum base quality threshold of score 20 (-q 20) and a strict minimum variant allele frequency cutoff of 1% (-t 0.01).

To incorporate global context into our phylogenetic analysis, global TSWV isolate sequences for each segment were retrieved from the NCBI GenBank database (accession numbers and metadata listed in supplementary table 6). A representative cohort of 18 global isolates was chosen based on the host species, collection years and geographical regions. The combined dataset consisting of 127 TSWV sequences (108 NC sequences, TF2 -original, and 18 global isolates) was aligned using MAFFT v.7 (47).

### 4) Data analyses

#### Time-calibrated phylogeny trees by segments

Time-calibrated phylogenetic trees were reconstructed independently for the S, M, L segments using the Bayesian evolutionary analysis suite (BEAST 2) v. 2.7.7 (48). For global TSWV isolates missing exact collection days or months, samples were assumed to have been collected on the first day of the corresponding year or month. Nucleotide substitutions were modeled using a General Time Reversible substitution matrix with a four-category gamma distribution to account for rate variation among sites (GTR + Γ4). A strict molecular clock model was assumed for the overall substitution rate. A log-normal prior distribution was placed on the clock rate parameter with a mean of 3.0 ✕ 10^−4^ substitutions per site per year (parameterized in the real space) and a standard deviation of 0.8. We assumed a constant population size coalescent tree prior. The Markov chain Monte Carlo (MCMC) sampler was run for 50 million iterations. The convergence and stationarity of the MCMC chains were verified using Tracer v.1.7.2 (49), ensuring that all continuous parameters reached an Effective Sample Size (ESS) greater than 200 after discarding the initial 10% of the chain as burn-in. Maximum clade credibility (MCC) trees were annotated using TreeAnnotator (48) after burn-in removal and visualized on Figtree v.1.4.5 (50). Time-calibrated phylogenetic trees were also reconstructed for TSWV-NC isolates only under the same model and priors.

#### Reassortment tanglegrams

To track potential reassortment events across the three genomic segments, topological discordance across the three MCC time-calibrated trees was first visually evaluated via tanglegrams. The Python package Espalier (51) integrated with the baltic visualization library v.0.9.0 (https://phylo-baltic.github.io/baltic-gallery/), was used to plot tanglegrams.

#### Discordance-based reassortment analysis

Classic methods for detecting reassortment rely on identifying topological discordance between segment trees and testing whether this discordance is statistically well-supported (52). While this can be useful for determining whether any reassortment has occurred, it does not identify individual reassortment events nor quantify the statistical support for individual events. We therefore extended classic discordance-based methods to identify individual ressortment events.

The logic behind our approach can be illustrated by considering the topological effect of a single reassortment event between two segment trees *T_1_* and *T_2_*. At a reassortment event, the reassortant or child lineage acquires its segments from different parent lineages. The reassorted lineage therefore has different parent lineages in each segment tree. The topological effect of reassortment is equivalent to a subtree-prune-regraft (SPR) move that prunes the reassortant lineage from its parent in *T_1_* and regrafts it to a different parent in *T_2_* (Supplementary figure 8).

We can therefore identify all potential reassortment events between segment trees by identifying the SPR moves separating two trees. To do this, we first compute the maximum agreement forest (MAF) between a given pair of trees using Espalier (51). The MAF identifies all subtrees that would need to be pruned to reconcile the topological discordance between trees and thereby identifies the relevant SPR moves as potential reassortment events.

However, each potential reassortment event could have arisen due to phylogenetic error in reconstructing the segment trees rather than a true reassortment event. We therefore perform a likelihood ratio test (LRT) to quantify the statistical support for a given reassortment event. To isolate the topological impact of a potential reassortment event involving subtree *V* from other discordances between trees, we first create copies of *T_1_* and *T_2_*, referred to as *T_1_\** and *T_2_\**. We then prune *V* from *T_1_\** and regraft it back onto *T_1_\** at the position of its parent branch in *T_2_*.

Likewise, we prune *V* from *T_2_\** and regraft it back at the position of its parent branch in *T_1_*. *T_1_\** and *T_2_\** are therefore left identical to *T_1_* and *T_2_* except the topological effect of the potential reassortment event involving *V* has been reversed by pruning and regrafting *V* onto its parent position in the alternate tree (Supplementary figure 8).

We then compare the likelihood of the sequence data *S_1_* and *S_2_* for each segment under a model allowing for an individual reassortment event against a simplified or reduced model without the reassortment event. The likelihood of the sequence data allowing for reassortment is simply the likelihood of the sequence data given the two initial trees *T_1_* and *T_2_*:

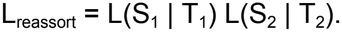

The likelihood of the sequence data under the simplified model without the ressortment event is computed as:

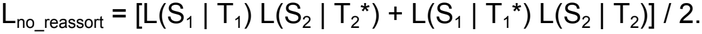

Thus, *L_no_ressort_* computes the likelihood of the sequence data given *T_1_* and *T_2_* but with the topological effect of the ressortment event involving subtree *V* eliminated. Note that since we do not know the true parent of *V*, *L_no_ressort_* averages the sequence likelihood over two alternative scenarios: *L(S_1_ | T_1_) L(S_2_ | T_2_*)* gives the likelihood with *V* attached to its parent in *T_1_* and *L(S_1_ | T_1_*) L(S_2_ | T_2_)* gives the likelihood with *V* attached to its parent in *T_2_*. But in either scenario the position of *V* remains fixed across segment trees.

Finally we compute the likelihood ratio test statistic:

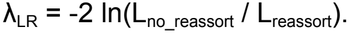

To determine whether the reassortment event is statistically well-supported by the sequence data, we use λ_LR_ to compute a p-value under an asymptotic chi-squared distribution χ^2^_k_ with the degree of freedom *k* = 1:

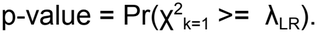

### Reassortment network reconstruction

Reassortment networks were reconstructed using CoalRe v1.0.4 in BEAST 2.7.7 (48, 53). A coalescent with reassortment and constant population size prior was placed on the network structure. Networks were inferred under a HKY substitution model with four gamma rate categories among sites. The estimated substitution model parameters and molecular clock rate were assumed to be shared (i.e. linked) across all three segments. For the clock rate, we set a LogNormal prior with a mean of 0.0004 mutations per site per year and a standard deviation of 0.1, reflecting the range of clock rate estimates obtained from the segment-specific time-calibrated trees. For the reassortment rate, we set an exponential prior with a mean rate of 0.1 per year. Only the TSWV-NC isolates (n=109) were included in the reassortment analysis. Reassortment networks were visualized by extending baltic v.0.9.0 to plot the networks in the style of a subway map showing which ancestral segments each lineage carries as colored parallel lines. Reticulations in the network at reassortment events are colored based on which segment the minor parent (contributing one segment) donated.

### Genetic structure by host and geographic location (PCA and PERMANOVA)

We visually explored whether TSWV isolates cluster by host or geographic location using principle components analysis (PCA). We first computed a matrix of uncorrected pairwise nucleotide distances between all samples for each segment individually. Gaps and ambiguous bases were ignored. The PCA was then run on this distance matrix using the PCA function in scikit-learn v1.7.2. For visualization, the isolates were projected onto the first two principle components and colored by either host (tobacco, tomato, pepper, peanut, or other) or by North Carolina physiographic region (Coastal Plain, Eastern Piedmont, Central Piedmont, Western Piedmont or Mountains).

To measure how much genetic variation is associated with host versus geography, we used permutational multivariate analysis of variance (PERMANOVA, (54, 55)) and variance partitioning (56, 57). PERMANOVA was run on each genome segment separately using the same pairwise distance matrices as in the PCA. The proportion of variation explained by host versus geography was computed by comparing R² values under three models: host group alone, geography alone, and host group plus geography. The variation explained uniquely by host was computed as R²(host + geo) − R²(geo); uniquely by geography as R²(host + geo) − R²(host); jointly by both as R²(host) + R²(geo) − R²(host + geo); and unexplained as 1 − R²(host + geo). The shared fraction reflects confounding between host and location which cannot be attributed to either factor alone. We tested the marginal effect of each factor after accounting for the other with a pseudo-F statistic. Significance was assessed by comparing the observed pseudo-F with its distribution under 9,999 random permutations of isolates.

### Structured coalescent phylogeographical analysis

We estimated the migration rates between plant host species under a structured coalescent model using MASCOT v3.0.7 (53) implemented in BEAST v.2.7.7 (48). Host species were categorized into five groups: tomato, pepper, peanut, tobacco and an “other” category including minor crops, weed and ornamental hosts. Nucleotide substitution was modeled using the HKY model with empirical base frequencies and among-site rate heterogeneity modeled via a discrete gamma distribution with four rate categories. For all S, M, L genomic segments, a log-normal prior distribution was placed on the clock rate parameter with a mean of 3.0 ✕ 10^−4^ substitutions per site per year (parameterized in the real space) and a standard deviation of 0.3. Constant effective population sizes per host deme was assigned a log-normal prior (M=0, S=1), and asymmetric backward-in-time migration rates (b) between host states were assigned an exponential prior (mean=1.0). The MCMC was run for 100M iterations and its convergence and stationarity were verified using Tracer v.1.7.2 (49), ensuring that all continuous parameters reached an ESS greater than 200 after discarding the initial 30% of the chain as burn-in.

To visualize transmission pathways across host species, backward-in-time asymmetric migration rates (b) in units of migrations per lineage per year were extracted from the post-burn-in posterior log files. Because MASCOT parameterizes migration rates backward in time, each backward rate b _i→ j_ was mapped to its corresponding forward in-time rate from source host j to recipient host i. Posterior median migration rates and 95% HPD intervals were computed for all pairwise host transitions in Python and visualized as directed source-to-recipient heatmaps.

### Firth multinomial regression analysis for host associated intrahost variants

We used firth multinomial regression to identify intrahost single nucleotide variants (iSNVs) and indels (insertions/deletions) in coding regions that are significantly associated with particular host species. Variants in strong lineage disequilibrium (LD) with other variants (pairwise Pearson correlation |r| > 0.95) were removed from the analysis. Variants with an average allele frequency <0.005 across samples or zero variance across samples were also excluded. Indels were identified relative to the reference genome (TSWV-TF2-original). Only indels that recurred across multiple samples were retained for statistical testing.

For each iSNV or indel, we fit a multinomial logistic regression model predicting host species as a function of within-host variant frequency, using tomato as the reference host species. Model parameters were estimated using Firth’s penalized likelihood method (58), which adds the Jefferys invariant prior penalty ½ ln |I(**θ**)| , where I(**θ**) is the Fisher information matrix, to the multinomial log-likelihood to obtain finite, first-order bias-reduced estimates. Penalized log-likelihoods were maximized via Broyden-Fletcher-Goldfardb-Shanno (BFGS) optimization in SciPy (59)in Python.

Overall association between each iSNV and host species was evaluated using a penalized likelihood-ratio test (LRT) comparing the full model against an intercept-only null model. P-values were adjusted across all tested iSNVs using the Benjamini-Hochberg false discovery rate (FDR) procedure (q< 0.05). For FDR-significant polymorphisms, odds ratios (ORs) based on intrahost variant frequencies were computed per host alongside 95% profile penalized-likelihood confidence intervals and 1-degree-of-freedom penalized LRT p-values.

We further used multinomial logistic regression with an elastic-net penalty (scikit-learn, SAGA solver) to see whether the frequencies of within-host variants could reliably predict host species. Variants were filtered as described above. Only SNVs in coding regions were included as predictors; indels and non-coding sites were excluded. Regularization was performed by 5-fold stratified cross-validation maximizing classification (i.e. predicted host) accuracy. Predictive performance was assessed by 10 repeats of 5-fold stratified cross-validation. Predictive accuracy was compared against the accuracy of always predicting the most common host.

### Viral genome evolution: site-level episodic selection

Before constructing the episodic selection analysis, recombination analysis using 3SEQ (60) was conducted for all three segments. After removing the sample #110, there is no recombination triplet identified in the segment S, but two recombinant sequences in the segment M, 7 recombinant sequences in the segment L. Recombinant sequences from segment M and L were removed for the episodic selection analysis to avoid confounding due to homoplasies caused by recombinaiton.

To identify codon sites within each gene under episodic diversifying selection across all TSWV-NC isolates, we employed the Mixed Effects Model of Evolution (MEME) (61) implemented in Hyphy Vision v2.5 (62). Maximum likelihood phylogenetic trees for each gene were constructed using IQ-TREE (63) under the best-fit substitution model, with 1,000 ultrafast bootstrap replicates. In-frame codon alignments for each gene were verified to ensure proper translation, and terminal stop codon was removed for each gene as required by the MEME framework. Output JSON files were visualized using Hyphy Vision and codon sites with p-values ≤ 0.1 from the likelihood ratio test (LRT) were assigned as sites under episodic diversifying selection. For each identified site, we extracted and recorded the site-specific synonymous substitution rate (*α*), non-synonymous substitution rate under positive selection (β+), LRT statistic, the number of branches under positive selection at that site, and the list of most common codon substitutions.

### Estimation of AAV fitness effects with multi-type birth-death models

We used multi-type birth-death (MTBD) phylodynamic models to estimate the fitness effects of amino acid variants. In particular, we used extensions of MTBD models that allow for multiple variants to impact the growth rate or population-level fitness of lineages in the phylogeny (65, 66). We considered the fitness effects of four AAVs on the S segment: NSs R13K, N E40G, N S222C and N T255A. These four AAVs were assumed to have multiplicative fitness effects on the population-level fitness of lineages carrying these variants. Given the observed genotypes of sampled viruses, the ancestral state of these four sites was probabilistically reconstructed for all lineages in the S-segment phylogeny using PastML v. 1.9.5 (67).

The joint posterior distribution of fitness effects was inferred from the fixed S segment MCC phylogeny and reconstructed ancestral states using the multi-feature birth-death inference framework of (68). Briefly, estimated variables were sampled from their posterior using gradient-based Hamilton Monte Carlo performed in NumPyro v. 0.19 (69) (with the gradients in the phylodynamic likelihood evaluated using autodifferentiation in JAX v. 0.72). To avoid overfitting, Laplace shrinkage priors were placed on each fitness effect with a tuneable variance learned from the data. Semi-informative LogNormal priors were set on the background birth and death rates shared among all lineages, with a prior mean = 1.0 and std dev = 0.2 (on a linear scale). Because the birth rate, death rate and sampling fraction are jointly unidentifiable under a MTBD model, we assumed a fixed sampling fraction *s* = 0.0001. While the true sampling fraction is unknown, a sensitivity analysis which varied the sampling fraction across several orders of magnitude showed that while estimated birth and death rates strongly depend on the assumed value of *s*, the estimated fitness effects of the four AAVs were largely invariant to assumed sampling fractions.

## Data Availability

Code to reproduce our bioinformatic pipeline and data analysis is freely available at https://github.com/davidrasm/tswv-field-genomics. This repository also includes BEAST 2 XML input files to replicate all phylogenetic and phylodynamic analyses. Consensus genome sequences for all 109 TSWV isolates have been deposited on NCBI GenBank with accession numbers QB586655 - QB586981.

## Acknowledgements

We would like to thank the following people for providing TSWV samples or assisting with field collections: George Kennedy, Daisy Ahumada, LeAnn Lux, Inga Meadows, Jeff Dunne, Matt Bertone, Swarna Moparthi, Ashley Philbrick, Cora McGehee, Anna Whitfield, Andrew Oakley, Grace Tisone, Kimberly Webb, Jeremy Machacek, Maggie James, Harris Cannady and Holly McInnes. We extend special thanks to the North Carolina State University Plant Disease and Insect Clinic for their support in acquiring additional isolates. We are also grateful to the NC State Extension Research Stations and local North Carolina farmers for facilitating field access and supporting this work. X.W. and D.A.R. were supported by the U.S. National Science Foundation award 2142931.

