## Supplementary information for "Genomic epidemiology of Tomato spotted wilt virus in North Carolina reveals frequent reassortment, limited host adaptation and a rapid segment-specific expansion"

Supplementary figures:

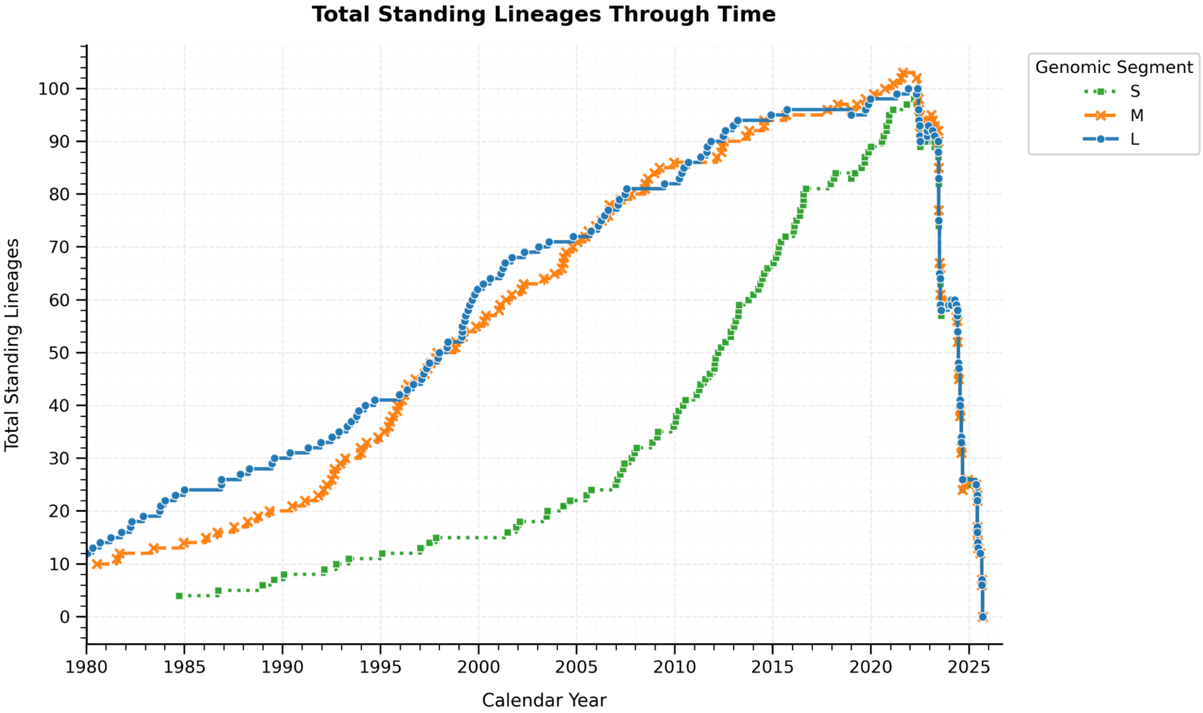


**Supplementary figure 1:** Lineage-through-time plot for all 109 TSWV-NC lineages. Each colored line represents a different genomic segment.

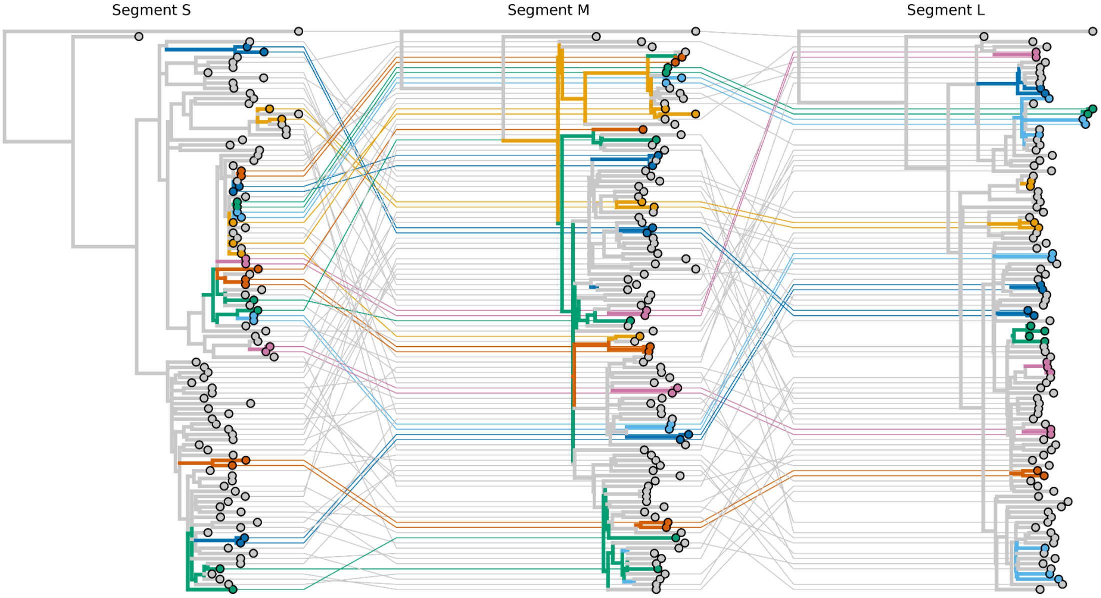


**Supplementary figure 2:** Tanglegrams showing the topological discordance between segment trees for all 109 TSWV-NC lineages. Each colored subtree represents a subtree-prune-regraft (SPR) event identified by the maximum agreement forest between each pair of trees and therefore a potential reassortment event. Subtrees consisting only of a single tip (singletons) are not colored to avoid visual clutter.

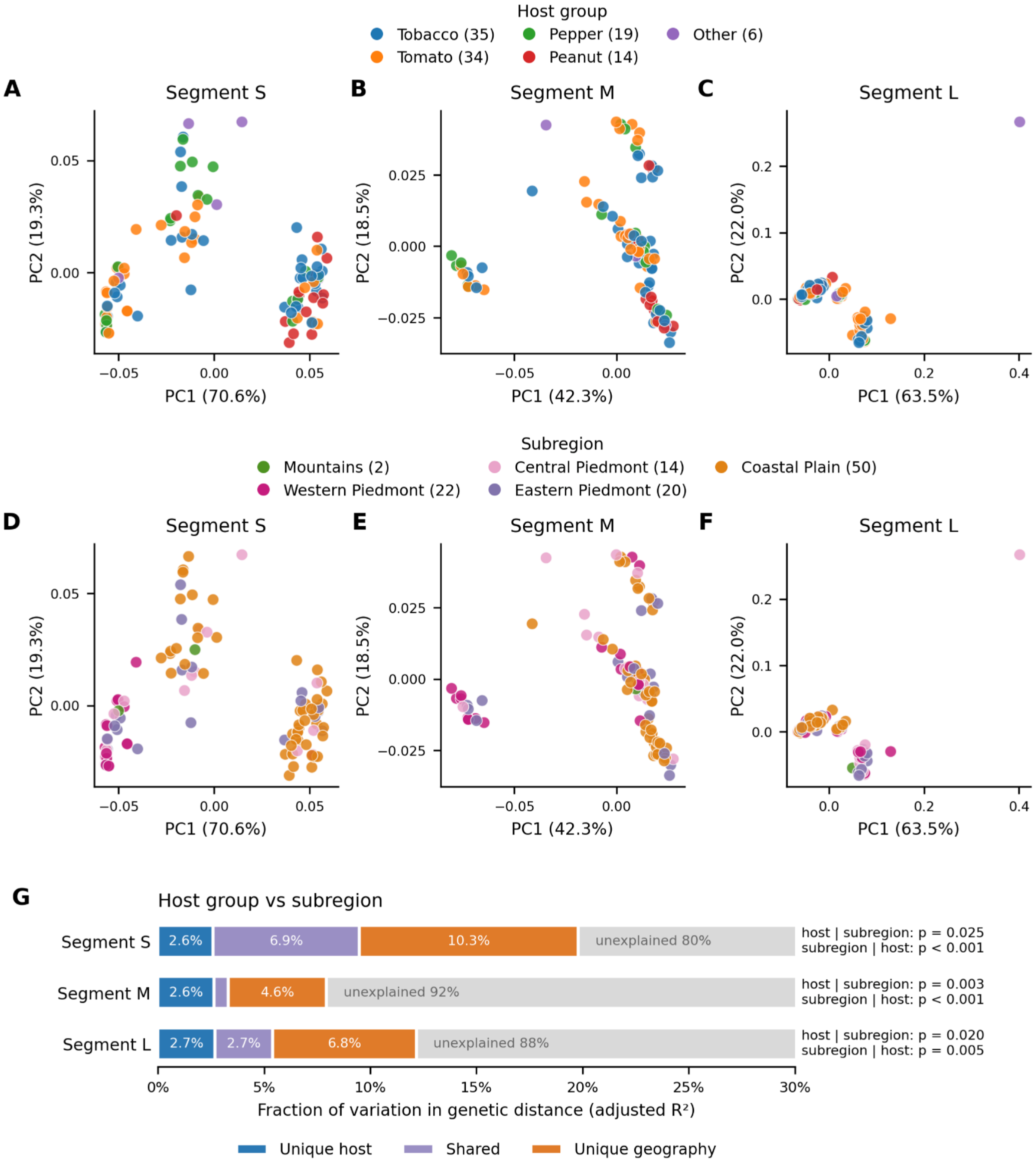


**Supplementary figure 3:** Genetic structure of the TSWV-NC population visualized through a principle components analysis (PCA) of pairwise genetic distances between samples. (A-C) Pairwise distances are projected onto the first two principal components with samples colored by host (tobacco, tomato, pepper, peanut, or other). (D-F) Same as in A-C but with samples colored by North Carolina physiographic region (Coastal Plain, Eastern Piedmont, Central Piedmont, Western Piedmont or Mountains). (D) Variance in pairwise distances explained by either host species or geographic subregion. Adjusted $R^2$ values and p-values were obtained from a permutational multivariate analysis of variance (PERMANOVA).

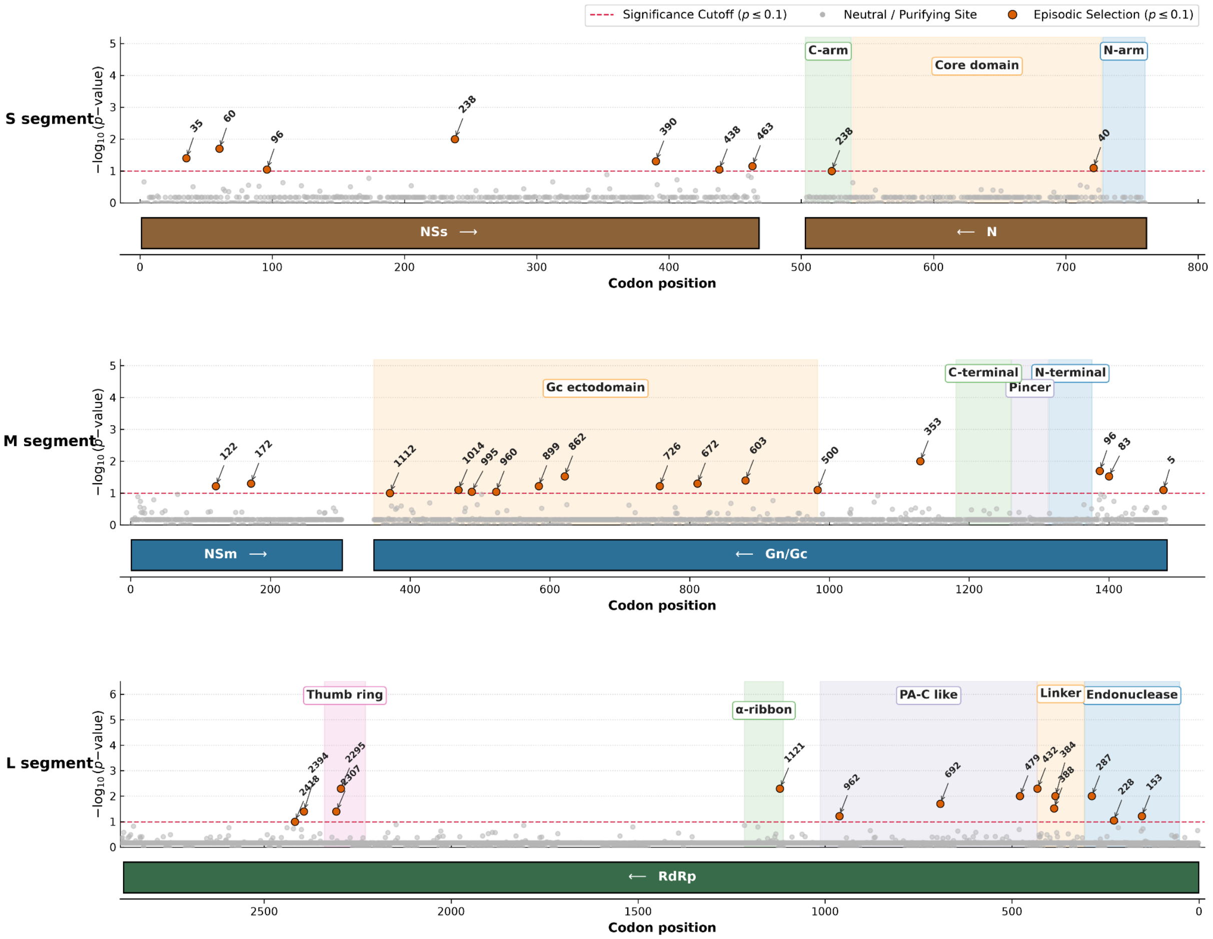



**Supplementary figure 4:** Codon positions identified to be under episodic diversifying selection by MEME.The negative $\log_{10}$-transformed p-value of the MEME likelihood ratio test is shown for each coding position. Colored dots represent codons identified to be under episodic selection with significant p-values. Domains within the five protein-coding regions of TSWV are labeled according to the nomenclature of (27, 28).

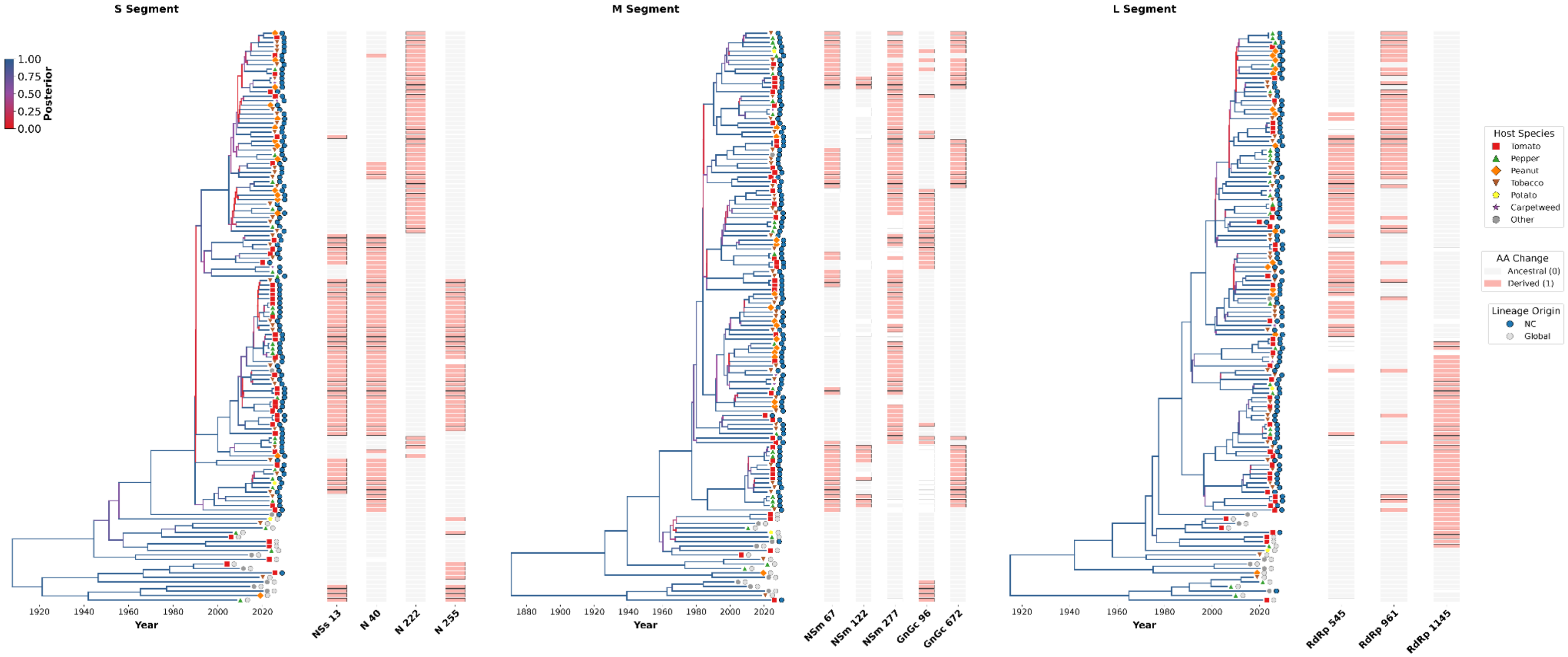

S Segment
1.00
0.75
0.50
0.25
0.00
Posterior
1920 1940 1960 1980 2000 2020
Year
NSs 13
N 40
N 222
N 255
M Segment
1880 1900 1920 1940 1960 1980 2000 2020
Year
NSm 67
NSm 122
NSm 277
GnGc 96
GnGc 672
L Segment
1920 1940 1960 1980 2000 2020
Year
RdRp 545
RdRp 961
RdRp 1145
Host Species
Tomato
Pepper
Peanut
Tobacco
Potato
Carpetweed
Other
AA Change
Ancestral (0)
Derived (1)
Lineage Origin
NC
Global

**Supplementary figure 5:** Time-calibrated MCC phylogenetic trees for each genomic segment. Clade-defining mutations and selected host-associated variants are displayed in the feature matrix adjacent to each segment’s MCC phylogeny. Tip shapes represent the host species and geographical origin of each sample. Branches are colored by their Bayesian posterior support values. Ancestral and derived alleles are distinguished by color in each column. Global TSWV isolates are included in the tree. The resistance-breaking (RB) mutation NSm D122G is also indicated as the derived allele in the M segment.

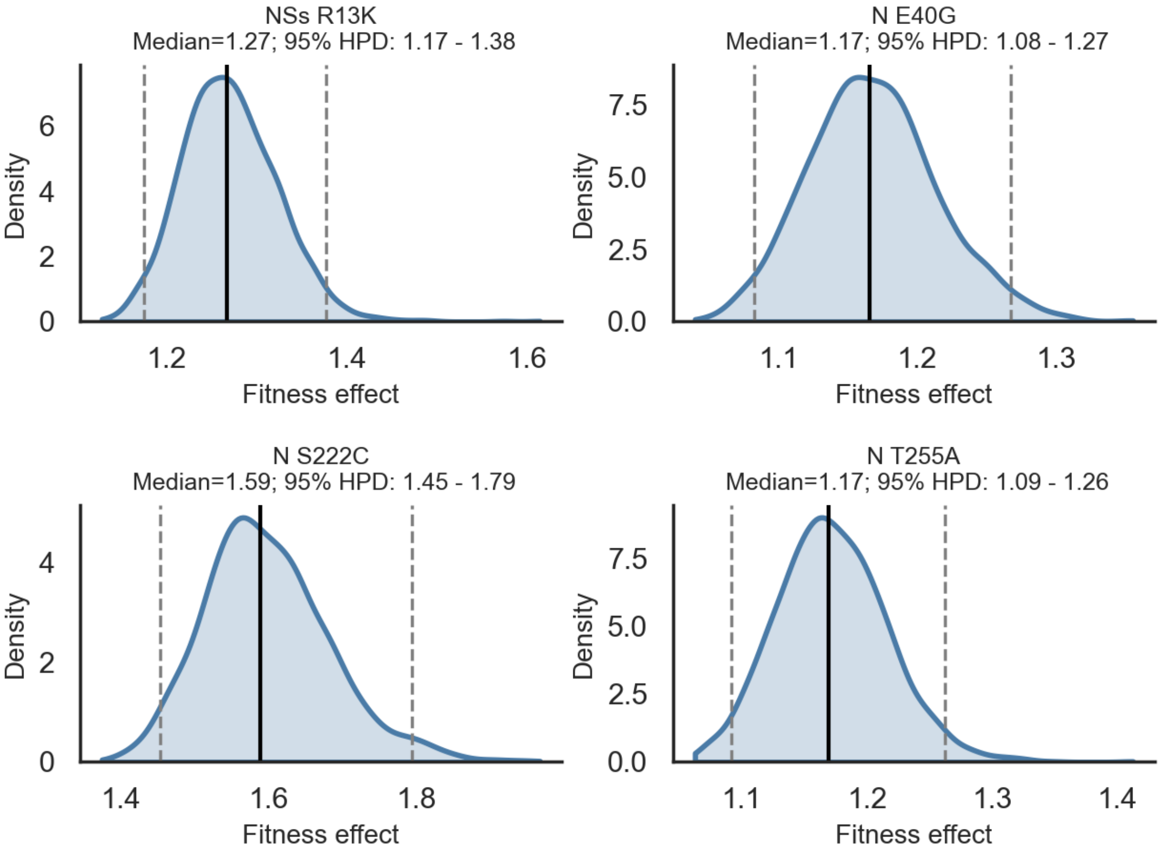


**Supplementary figure 6:** Inferred posterior distribution of population-level fitness fitness effects of the clade-defining S-α (N S222C) and S-β mutations (NSs R13K, N E40G and N T255A). Fitness effects were estimated under a multi-type birth-death phylodynamic model from the S-segment MCC phylogenetic tree. Posterior median and 95% HPD values are indicated for each mutation. Mutations are assumed to have multiplicative effects on fitness, such that a neutral mutation will have a fitness effect of 1.0.

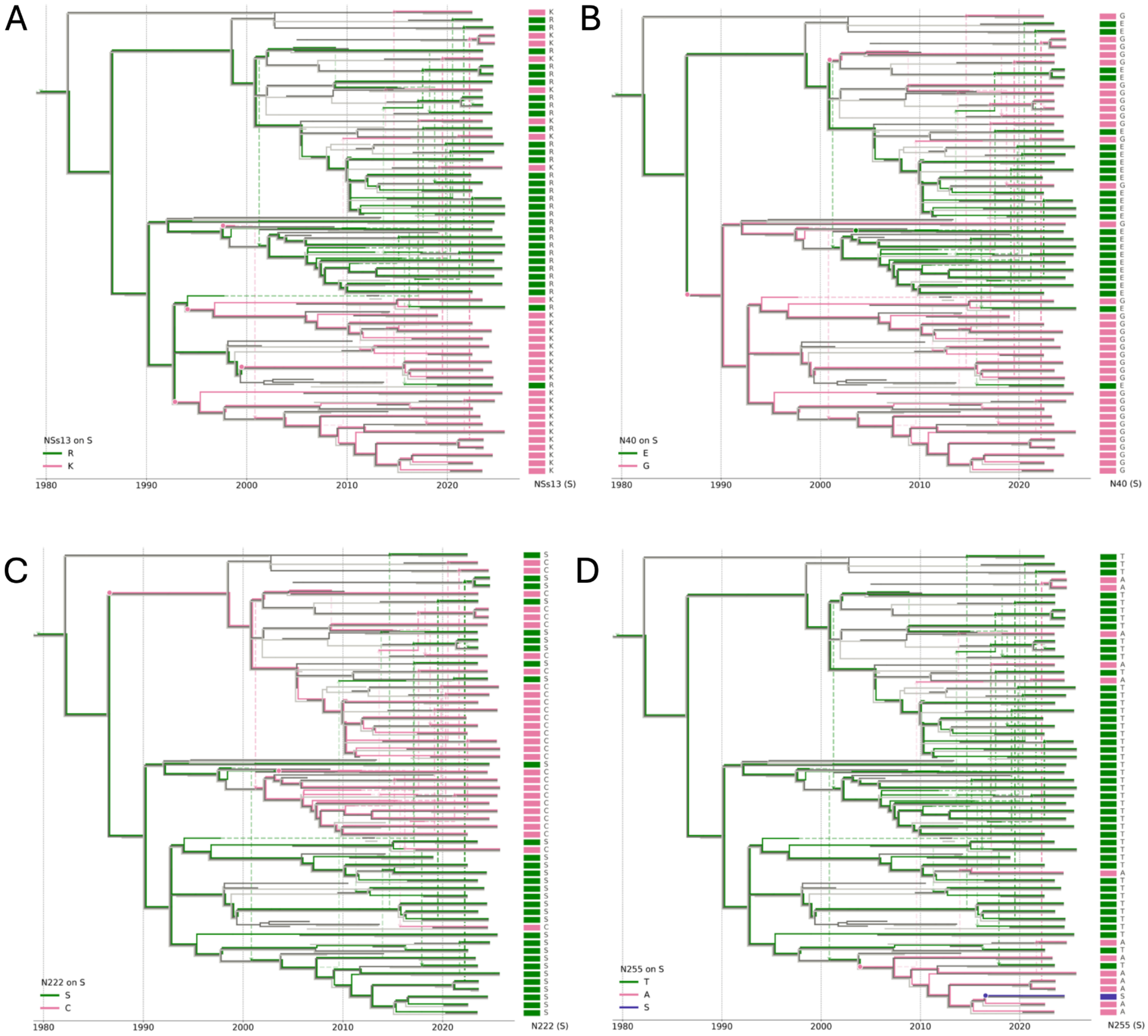


**Supplementary figure 7:** Horizontal transfers of the clade-defining S-α (N S222C) and S-β mutations (NSs R13K, N E40G, N S222C and N T255A) through reassortment. Each subplot shows the same maximum clade credibility (MCC) reassortment network reconstructed by CoalRe for 40 representative isolates. Lineages in each reassortment network are colored according to the reconstructed ancestral state of the focal amino acid. Reassortment events (vertical dashed lines) are colored by the reconstructed ancestral amino acid of the S-segment transferred at the event. Ancestral states were reconstructed by maximum parsimony.

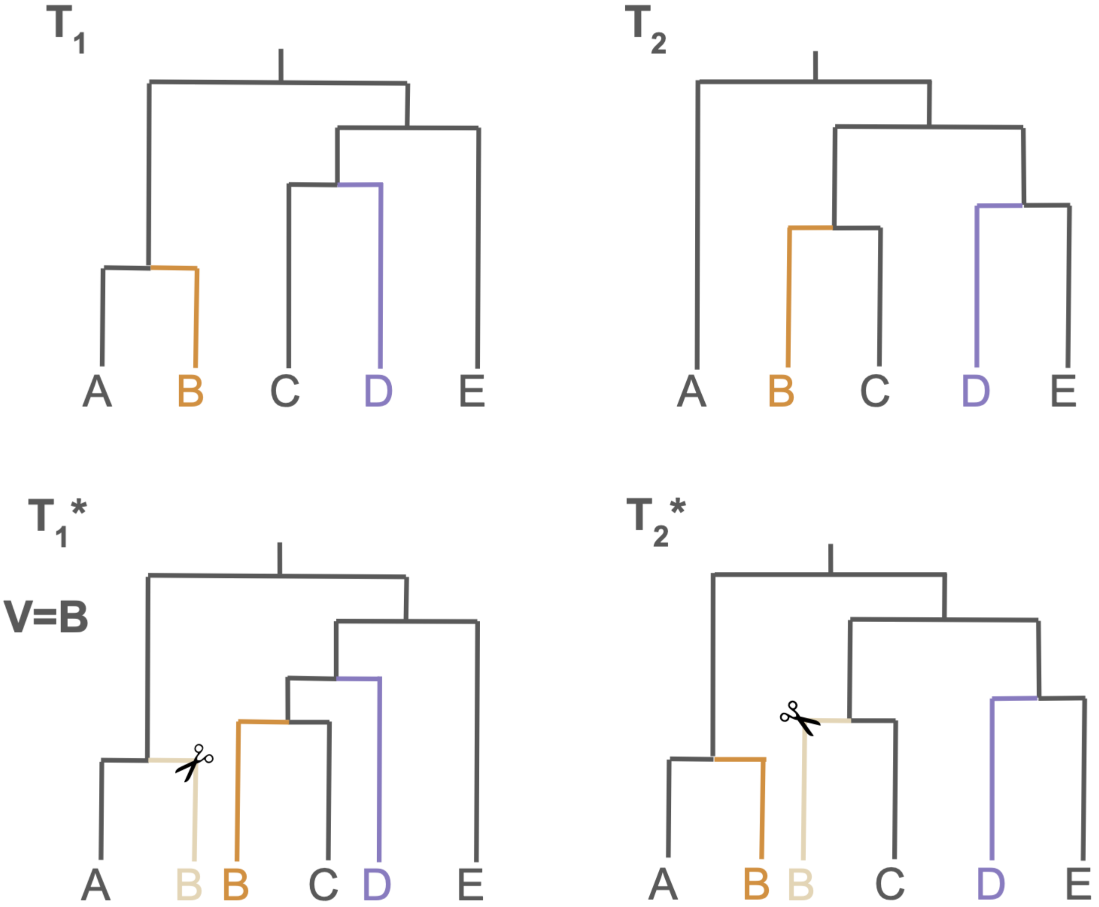


**Supplementary figure 8:** Schematic illustrating the logic behind the likelihood ratio test for individual reassortment events. Trees $T_1$ and $T_2$ represent two hypothetical segment trees with discordant topologies due to two reassortment events shown in orange and purple. Since each reassortant event combines segments from two parent lineages, reassortants (here lineages *B* and *D*) have alternate parental lineages in each segment tree. The topological effect of a reassortment event is equivalent to a subtree-prune-regraft (SPR) operation that prunes a lineage from its parent lineage in one segment tree and regrafts it to an alternate parent lineage in another segment tree. To test the statistical support for a potential reassortment event we reverse the topological effect of the corresponding SPR operation. Here the subtree $V=B$ is pruned from its original position in trees $T_1$ and $T_2$ and regrafted to its alternate positions in trees $T_2$ or $T_1$, respectively, to generate trees $T_1^*$ and $T_2^*$. For example, the position of subtree *B* in $T_1^*$ is moved to its position in $T_2$ but the position of the other reassortant lineage (*D*) in $T_1$ is preserved. $T_1^*$ is therefore left topologically identical to $T_1$ except with respect to the position of *B*. Trees $T_1^*$ and $T_2^*$ form the basis of a likelihood ratio test that compares the likelihood of the sequence data without a given reassortment event against the likelihood of the data with a given reassortment event.

Supplementary tables:

**Supplementary table 1:** Statistically significant host-associated single nucleotide variants (SNVs) based on intrahost variant frequencies. Both synonymous and nonsynonymous variants are included, with the corresponding amino acid change indicated. Odds ratios (OR) give the $\log_2$ odds of a mutation occurring in each host based on its intrahost frequency.

| Gene region /Protein | Nucleotide substitutions | Amino acid substitutions | Peanut_OR | Pepper_OR | Tobacco_OR |
| --- | --- | --- | --- | --- | --- |
| NSs | A38G | K13R | 6.6 | 1.6 | 1.8 |
| NSs | T99C | H33H | 5.1 | 0.3 | 1.9 |
| NSs | T161C | V54A | 7.5 | 0.9 | 3.4 |
| NSs | T164A | V55E | 29.3 | -0.5 | 2.4 |
| NSs | T444C | I148I | 3.2 | -0.6 | 1.6 |
| NSs | G486A | L162L | -3.9 | -1.0 | -2.0 |
| NSs | T489C | S163S | 5.3 | 0.6 | 2.1 |
| NSs | A519G | E173E | -4.4 | -0.4 | -1.7 |
| NSs | A864G | T288T | -16.1 | -4.6 | -5.0 |
| NSs | C1014T | L338L | 13.0 | 3.9 | 11.6 |
| NSs | G1016T | W339L | 17.8 | -0.5 | 3.4 |
| NSs | A1194G | E398E | -7.2 | -2.2 | -2.3 |
| N | A742G | V12V | 4.4 | 0.8 | 1.7 |
| N | C659T | G40E | 7.7 | 1.6 | 2.1 |
| N | G478A | I100I | 4.9 | 0.4 | 1.5 |
| N | A271G | Y169Y | -5.6 | -1.6 | -2.0 |
| N | G247A | L177L | -3.8 | -0.7 | -1.6 |
| N | A241G | I179I | -4.4 | -1.0 | -2.2 |
| N | A121G | L219L | 4.1 | 0.3 | 1.8 |
| N | T114A | S222C | 7.2 | 1.2 | 2.2 |
| N | T15C | T255A | -6.0 | -1.6 | -2.0 |
| NSm | T341C | F81L | -5.1 | 0.8 | -0.7 |
| NSm | T557C | I186T | -14.1 | -3.1 | -2.6 |
| NSm | A874C | N292H | 3.5 | 1.8 | -0.2 |
| GnGc | T3334C | I1112V | 6.6 | 2.6 | 4.4 |

| | | | | | |
|---|---|---|---|---|---|
| GnGc | T3273C | G1091G | 4.8 | 0.4 | 2.0 |
| GnGc | G2547A | D849D | -2.2 | -7.5 | 2.7 |
| GnGc | G2015A | S672L | -11.4 | -0.5 | -2.6 |
| GnGc | T774C | E258E | 3.9 | -1.2 | 1.8 |
| GnGc | T269C | E90G | 3.2 | -2.4 | 1.6 |
| GnGc | T261C | R87R | 5.2 | 0.4 | 1.8 |
| GnGc | G86A | T29I | 8.1 | 0.5 | 1.8 |
| RdRp | C354T | P118P | 3.2 | 1.7 | -0.1 |
| RdRp | C453T | F151F | -5.1 | -2.3 | -0.8 |
| RdRp | C1248T | Y416Y | -2.5 | -2.6 | -0.7 |
| RdRp | T1353C | Y451Y | 5.4 | 1.6 | 0.7 |
| RdRp | A1513G | I505V | -5.1 | -2.4 | -1.6 |
| RdRp | A2007T | I669I | -5.2 | -1.6 | -0.9 |
| RdRp | A2823G | K941K | 3.6 | 3.1 | 1.9 |
| RdRp | C4227T | C1409C | -5.0 | -2.2 | -0.9 |
| RdRp | C4600T | L1534L | -4.2 | -2.0 | -1.5 |
| RdRp | C6094T | L2032L | -5.0 | -2.3 | -1.1 |
| RdRp | A6324T | A2108A | -4.6 | -2.4 | -1.0 |
| RdRp | A6693G | G2231G | 5.8 | 2.3 | 1.4 |
| RdRp | C6768T | D2256D | -3.7 | -1.9 | -0.9 |
| RdRp | C6823T | H2275Y | -4.5 | -2.4 | -0.5 |
| RdRp | A7043T | E2348V | -3.9 | -4.3 | -0.5 |
| RdRp | T7194C | T2398T | -4.8 | -1.6 | -0.6 |

**Supplementary table 2:** Significant host-associated indel frequencies across protein-coding regions. Only indels recurring across multiple samples were evaluated. Odds ratios (OR) give the $\log_2$ odds of an indel occurring in each host based on its intrahost frequency.

| Gene region /Protein | Ref | Nt position (relative position in each gene region) | Alt | Frame impact | Peanut OR | Pepper OR | Tobacco OR |
| --- | --- | --- | --- | --- | --- | --- | --- |
| NSs | C | 156 | +A | Frameshift | -5.1 | -0.3 | -1.9 |
| NSs | C | 700 | +AAGCTTTTGTCA | In-frame | 5.2 | 0.7 | 2.6 |
| NSs | C | 700 | +AAGCGTTTGTCA | In-frame | -6.4 | 1.0 | -2.1 |
| RdRp | C | 1718 | +A | Frameshift | -43.7 | 23.3 | -25.9 |

**Supplementary table 3:** Codon positions showing evidence of being under episodic diversifying selection by the Mixed Effects Model of Evolution (MEME) codon substitution model. Test statistic reported include the synonymous rate ($\alpha$), non-synonymous rate ($\beta+$) for sites under positive selection, likelihood ratio test (LRT) statistic, p-value, the number of branches that undergo selection at that site and the list of most common codon substitutions at that site.

| Gene region /Protein | codon | $\alpha$ | $\beta+$ | LRT | p-value | #branches | list of most common codon substitutions at this site |
| --- | --- | --- | --- | --- | --- | --- | --- |
| NSs | 35 | 0.000 | 3133.45 | 4.716 | 0.0437 | 2 | CTT> TTT [2] |
| NSs | 60 | 0.032 | 9591.49 | 6.678 | 0.0159 | 1 | GCA> GGA [1] |
| NSs | 96 | 0.120 | 122.13 | 3.336 | 0.0895 | 5 | GTC> ATT [4], GTT> TTT [1] |
| NSs | 238 | 15.488 | 71292.48 | 19.534 | 0.0000 | 3 | GTC > GTT [2], GTC > ATT, GTC > TGC [1] |
| NSs | 390 | 0.000 | 45.52 | 4.559 | 0.0473 | 3 | GCC > GTC [2], GCC > ATC [1] |
| NSs | 438 | 0.017 | 52.07 | 3.261 | 0.0931 | 1 | ATT > GCT [1] |
| NSs | 463 | 0.003 | 34.47 | 3.734 | 0.0727 | 4 | TAT > TGT [3], TAT > CAT [2] |
| N | 40 | 0.000 | 38.44 | 3.437 | 0.0849 | 2 | GAA > GGA [3], GGA >GAA [2] |
| NSm | 122 | 0.003 | 10.78 | 4.260 | 0.0553 | 4 | GAC > GGC [3] , GGC > GAC [1] |
| NSm | 172 | 0.000 | 18.99 | 4.446 | 0.0502 | 2 | ATT > ACT [7] |
| GnGc | 5 | 19.496 | 6476.91 | 3.471 | 0.0834 | 1 | AAA > AAG, AAA > CAA |
| GnGc | 83 | 3.787 | 290.92 | 5.172 | 0.0345 | 3 | ACC > ACT, ACC > ATC, ACC > GCC, ACC > GTC |
| GnGc | 96 | 0.002 | 44.20 | 6.612 | 0.0165 | 8 | ATT > GTT, ATT > ACT, ATT > TTT |
| GnGc | 353 | 8.104 | 9617.33 | 7.098 | 0.0129 | 3 | AAA > AAG [2], AAA > CAA |
| GnGc | 500 | 0.008 | 24.06 | 3.642 | 0.0763 | 5 | ACC > ACT [1], ACC > ATC, ACC > GCC, ACC > GTC |

| | | | | | | | |
|---|---|---|---|---|---|---|---|
| GnGc | 603 | 0.000 | 16.40 | 4.755 | 0.0428 | 5 | TTT > TCT [9], TTT > CTT [1], TTT >TTA |
| GnGc | 672 | 0.000 | 22.78 | 4.459 | 0.0499 | 4 | ATA > CTA [1], CTA > ATA, CTA > TTA, TTA > ATA |
| GnGc | 726 | 0.007 | 27.37 | 3.971 | 0.0642 | 4 | AAA > AGA [7] |
| GnGc | 862 | 4.935 | 33.33 | 5.511 | 0.0290 | 5 | AAC > GAC [3], AAC > AGC [2] |
| GnGc | 899 | 0.013 | 76.75 | 3.953 | 0.0649 | 6 | TCA > TTA [4], TTA > TCA [1] |
| GnGc | 960 | 0.000 | 20.03 | 3.376 | 0.0876 | 7 | TTT > CTT [4], TTT > TTA [3] |
| GnGc | 995 | 4.992 | 23.74 | 3.234 | 0.0944 | 0 | ATC > GTC [9], ATC > ATT [1], GTC > ATC |
| GnGc | 1014 | 0.001 | 17.84 | 3.479 | 0.0831 | 5 | GCT > ACT [3], GCT > TCT [2], ACT > TCT [1], GCT > GAT |
| RdRp | 153 | 0.043 | 1354.62 | 4.106 | 0.0599 | 1 | AGA > ACA [1] |
| RdRp | 228 | 0.001 | 70.12 | 3.386 | 0.0872 | 5 | GTT > ATT [5] |
| RdRp | 287 | 0.023 | 792.38 | 7.397 | 0.0110 | 1 | ACA > GAA [1] |
| RdRp | 384 | 0.002 | 42.99 | 8.015 | 0.0081 | 5 | CGA > CAA [7], CAA > CGA [1] |
| RdRp | 388 | 0.001 | 18.49 | 5.237 | 0.0334 | 4 | ATC > GTC [4], ATC > ACC [1] |
| RdRp | 432 | 0.000 | 339.99 | 15.974 | 0.0001 | 7 | AAA > AGA [3], AAA > GGA, AAA > GAA [1] |
| RdRp | 479 | 33.086 | 2965.92 | 8.644 | 0.0059 | 2 | GAA > GAG [2], GAA > GGA [1], GAA >TTG |
| RdRp | 692 | 7.162 | 2118.06 | 6.689 | 0.0158 | 2 | ACA > GCA [2], ACA > ACG [1], ACA > GAA |
| RdRp | 962 | 13.942 | 71.57 | 4.147 | 0.0586 | 7 | AAG > AGG [8], AGG > AAG [5], AAG > AAA [3] |
| RdRp | 1121 | 0.001 | 1234.86 | 10.882 | 0.0019 | 1 | GAG > AAT [1] |

| | | | | | | | |
|---|---|---|---|---|---|---|---|
| RdRp | 2295 | 10.427 | 9303.24 | 17.503 | 0.0001 | 1 | CAG > CAA [2], CAG > GCA [1] |
| RdRp | 2307 | 25.148 | 11329.54 | 5.124 | 0.0354 | 1 | TCA > TCG [1], TCA > TCT |
| RdRp | 2394 | 11.642 | 9252.03 | 4.994 | 0.0378 | 1 | GAA > CAA [1], GAA > GAG |
| RdRp | 2418 | 0.002 | 12.72 | 3.180 | 0.0971 | 2 | CAG > CGG [2] |

**Supplementary table 4:** Number of collected and sequenced TSWV samples from North Carolina from 2022 to 2025.

| Year | Host | County | #sequenced/ # total number of samples |
|---|---|---|---|
| 2022 | Tobacco *(Nicotiana tabacum)* | Jones | 1/1 |
| | | Granville | 6/8 |
| | | Wilson | 0/1 |
| | | Lee | 1/1 |
| | | Moore | 0/2 |
| | Tomato *(Solanum lycopersicum)* | Wake | 0/1 |
| | | Moore | 1/2 |
| | | Orange | 1/1 |
| | Peanut *(Arachis hypogaea)* | Wake | 1/1 |
| 2023 | Tomato *(Solanum lycopersicum)* | Guilford | 1/1 |
| | | Wake | 2/2 |
| | | Caswell | 0/1 |
| | | Rowan | 5/6 |
| | | Sampson | 2/2 |
| | | Orange | 0/2 |
| | | Randolph | 0/1 |
| | | Davie | 0/1 |
| | Tobacco *(Nicotiana tabacum)* | Granville | 8/12 |
| | | Lenoir | 1/13 |
| | Pepper *(Capsicum annuum)* | Sampson | 7/10 |
| | | Rowan | 5/9 |
| | Carpetweed *(Mollugo verticillata)* | Rowan | 1/3 |
| | Geranium *(Pelargonium hortorum)* | Wake | 1/1 |
| | Ranunculus asiaticus | Henderson | 1/1 |
| 2024 | Tomato *(Solanum lycopersicum)* | Brunswick | 1/1 |
| | | Wake | 2/2 |
| | | Robeson | 0/1 |
| | | Wilson | 1/1 |
| | | Orange | 1/2 |
| | | Henderson | 1/1 |

| | | | |
|---|---|---|---|
| | | Rowan | 7/7 |
| | | Sampson | 1/1 |
| | Pepper *(Capsicum annuum)* | Sampson | 5/5 |
| | | Wake | 0/1 |
| | Tobacco *(Nicotiana tabacum)* | Lenoir | 4/12 |
| | | Granville | 5/5 |
| | Peanut *(Arachis hypogaea)* | Bertie | 3/12 |
| | | Edgecombe | 3/4 |
| | | Jones | 1/1 |
| | Potato *(Solanum tuberosum)* | Carteret | 0/1 |
| | Carpetweed *(Mollugo verticillata)* | Granville | 1/1 |
| 2025 | Tomato *(Solanum lycopersicum)* | Richmond | 1/1 |
| | | Randolph | 1/1 |
| | | Chatham | 1/1 |
| | | Rowan | 5/5 |
| | Tobacco *(Nicotiana tabacum)* | Johnston | 2/5 |
| | | Jones | 1/3 |
| | | Lenoir | 2/4 |
| | | Wilson | 2/7 |
| | | Edgecombe | 1/6 |
| | | Cumberland | 1/3 |
| | Pepper *(Capsicum annuum)* | Wake | 1/1 |
| | | Rowan | 1/1 |
| | Carpetweed *(Mollugo verticillata)* | Edgecombe | 1/2 |
| | | Rowan | 0/1 |
| | Peanut *(Arachis hypogaea)* | Greene | 1/1 |
| | | Edgecombe | 3/4 |
| | | Bertie | 3/7 |

**Supplementary table 5:** Oligonucleotide primers used for whole-genome amplicon sequencing of TSWV isolates.

| Primer name | Pool | Sequence | Amplicon size (bp) | %GC | Tm (℃) |
| --- | --- | --- | --- | --- | --- |
| TSWV_S_1_LEFT | S1 | CTGTAATAAGAACACAGTACCAATAACC | 383 | 35.7 | 53.8 |
| TSWV_S_1_RIGHT | S1 | TTCAAATGACCTTGATGTTTCACTCC | | 38.46 | 60.68 |
| TSWV_S_2_LEFT | S2 | CTCAGCATGTGTATATCCCTATTTTTGA | 381 | 35.71 | 60.14 |
| TSWV_S_2_RIGHT | S2 | GGCTTGAAACTGTACAGCCATTC | | 47.83 | 60.62 |
| TSWV_S_3_LEFT | S1 | TTGTCTCCTGCTCAGCTCCA | 365 | 55 | 60.85 |
| TSWV_S_3_RIGHT | S1 | GGAAGCTTTKACAAAAGCYTGAGA | | 41.7 | 55.9 |
| TSWV_S_4_LEFT | S2 | TTGAAAGCAACAACAGAACTGTGA | 363 | 37.5 | 60.1 |
| TSWV_S_4_RIGHT | S2 | CATGAACAATGTTGTAAGGCTCCTTT | | 38.46 | 60.96 |
| TSWV_S_5_LEFT | S1 | AACAGTGTTGAGACAGCTTTAAACA | 373 | 36 | 59.97 |
| TSWV_S_5_RIGHT | S1 | GATATRGTTTGTGTGTTAGTTGGAAGAC | | 37.5 | 55 |
| TSWV_S_6_LEFT | S2 | CCTTTCAAAAACACTTGAATGTCTTCC | 254 | 37.04 | 60.47 |
| TSWV_S_6_RIGHT | S2 | AAAAGGCTGGACACAGCAAGA | | 47.6 | 57.2 |
| TSWV_S_7_LEFT | S1 | AGCAAGCACAAGCAATAAAGATAAAGAAAGC | 266 | 35.5 | 58.4 |
| TSWV_S_7_RIGHT | S1 | TGAAGAAAGGAAAAGAGTATGCTGC | | 40 | 60.2 |
| TSWV_S_8_LEFT | S2 | TCACTGTAATGTTCCATAGCAACACT | 370 | 38.46 | 61.19 |
| TSWV_S_8_RIGHT | S2 | CTCAATACTATCAAATCTAAGATTGCTTCCC | | 35.48 | 61.21 |

| | | | | | |
|---|---|---|---|---|---|
| TSWV_S_9_LEFT | S1 | GCAAGCCTCACAGACTT<br>AGCAT | 371 | 50 | 61.12 |
| TSWV_S_9_RIGHT | S1 | AGACCTTGAGTTTGAGG<br>AAGATCAG | | 44 | 60.66 |
| TSWV_S_10_LEFT | S2 | CAATCCTGTCTGAAGTTT<br>TCTTTATGGT | 382 | 35.71 | 60.81 |
| TSWV_S_10_RIGHT | S2 | CCTTAACACTCAGTCTTA<br>CAAATCATCAC | | 37.93 | 61.16 |
| TSWV_M_1_LEFT | M1 | GCAATCAGTGCGTCAGA<br>AATATACC | 357 | 44 | 60.93 |
| TSWV_M_1_RIGHT | M1 | TCTTGCAGAAAGATCAT<br>AACCCTCTG | | 42.31 | 61.3 |
| TSWV_M_2_LEFT | M2 | CCAAAGGAAAGATACTG<br>TTGAACACA | 360 | 38.46 | 60.4 |
| TSWV_M_2_RIGHT | M2 | TCAGTTATTGTCCCCTGA<br>CCCT | | 50 | 60.68 |
| TSWV_M_3_LEFT | M1 | CCTACAGGAAAACTTGT<br>GGTTGC | 348 | 47.83 | 60.49 |
| TSWV_M_3_RIGHT | M1 | GGATTATCAGCTTGCAA<br>GCCTC | | 50 | 56.2 |
| TSWV_M_4_LEFT | M2 | TGGTAATACCTCTAAACA<br>GAGCTATCAG | 381 | 39.3 | 55.5 |
| TSWV_M_4_RIGHT | M2 | CAAAAAACAATAAAAAG<br>AGTCTTCGGA | | 29.6 | 52.9 |
| TSWV_M_5_LEFT | M1 | TGATAGTGTTGCTCAGTT<br>ATCTTTTGATG | 444 | 34.48 | 60.97 |
| TSWV_M_5_RIGHT | M1 | TGATGATTCTGAAATCAA<br>CGCCCC | | 45.8 | 57.7 |
| TSWV_M_6_LEFT | M2 | GGTGAGAGAAATCCATA<br>GGTGGC | 348 | 52.17 | 61 |
| TSWV_M_6_RIGHT | M2 | CCGGAGAACATAATAGA<br>TCAAAATGATGAG | | 36.67 | 61.21 |
| TSWV_M_7_LEFT | M1 | TATAATCCCAGAAGCCC<br>CATGC | 348 | 50 | 60.14 |
| TSWV_M_7_RIGHT | M1 | TGCAACGGCTGTCTTCT<br>ATGC | | 52.38 | 61.38 |
| TSWV_M_8_LEFT | M2 | AGAGAGCAAGCATCTAT<br>AGAAATTGC | 355 | 38.46 | 60.01 |

| | | | | | |
|---|---|---|---|---|---|
| TSWV_M_8_RIGHT | M2 | GGAGATGACATGTCTTG<br>GGATTGT | | 45.83 | 60.95 |
| TSWV_M_9_LEFT | M1 | GATCTAAATCTGTATGTA<br>TCATATCCGCATG | 356 | 35.48 | 61.02 |
| TSWV_M_9_RIGHT | M1 | AGTGGCAGATGTTTGTA<br>TTTCTGGT | | 40 | 61.37 |
| TSWV_M_10_LEFT | M2 | TCAGCTTGAAACAAGGC<br>ATTTTCA | 356 | 37.5 | 60.46 |
| TSWV_M_10_RIGHT | M2 | TGAAGTGTCAGAAAAAT<br>ACACAACAGC | | 37.04 | 61.38 |
| TSWV_M_11_LEFT | M1 | TCTTGGAAACCAGTTAA<br>AGCTTGATTT | 345 | 33.33 | 60.64 |
| TSWV_M_11_RIGHT | M1 | CTGGAATGATTGCAGGA<br>GATTCTC | | 45.83 | 59.8 |
| TSWV_M_12_LEFT | M2 | TCAAAGATCAATGATTGT<br>CTAGGCAGA | 350 | 37.04 | 61.08 |
| TSWV_M_12_RIGHT | M2 | AGAAAGTATCTTTGGCA<br>CTAACATTGTT | | 32.14 | 60.55 |
| TSWV_M_13_LEFT | M1 | ACCCTAAAGAGCTTCCT<br>GTATAATCTG | 351 | 40.74 | 60.7 |
| TSWV_M_13_RIGHT | M1 | GGTTTGATCATTTTGTCT<br>CAAATGCC | | 38.46 | 60.56 |
| TSWV_M_14_LEFT | M2 | GACAGCCTGGAACATAA<br>AAACATCC | 354 | 44 | 61 |
| TSWV_M_14_RIGHT | M2 | TTGTTGCTCATAAACTGC<br>TTATGGA | | 36 | 55 |
| TSWV_M_15_LEFT | M1 | GCAGATGCAAATTTTAGT<br>ACATTCATGTG | 352 | 34.48 | 61.25 |
| TSWV_M_15_RIGHT | M1 | TGGATGGTGAGCACAAT<br>CTCTTG | | 47.83 | 61.13 |
| TSWV_M_16_LEFT | M2 | TCCAAGAAAAATTGATG<br>CAGGCTG | 358 | 41.67 | 60.88 |
| TSWV_M_16_RIGHT | M2 | AACTTATAACTCGTACCC<br>TACTAATGGAA | | 34.48 | 60.32 |
| TSWV_M_17_LEFT | M1 | GCAAAGTTCGATTTAGTT<br>ATTTTGCAGT | 358 | 32.14 | 60.65 |
| TSWV_M_17_RIGHT | M1 | AACTGCTTGAATGCTTCT<br>TCATTAAAATG | | 31.03 | 60.92 |

| | | | | | |
|---|---|---|---|---|---|
| TSWV_M_18_LEFT | M2 | CCTTCCGCTGAATCAGA<br>AACAC | 344 | 50 | 60.02 |
| TSWV_M_18_RIGHT | M2 | AGAAATAATTCGTGGAG<br>ACCATCCTG | | 42.31 | 61.35 |
| TSWV_M_19_LEFT | M1 | GACTCAGCAAAAATAGG<br>GATGGTTG | 365 | 44 | 60.77 |
| TSWV_M_19_RIGHT | M1 | AACAAAAACCTTAATCC<br>AGACATCTTGAA | | 31.03 | 60.98 |
| TSWV_L_1_LEFT | L1 | GGTAACAACGATTTTAA<br>GCAAACATGAACATT | 412 | 31.3 | 57.2 |
| TSWV_L_1_RIGHT | L1 | AGTGCATGCTCTATCTCC<br>ACTTCA | | 45.8 | 57.8 |
| TSWV_L_2_LEFT | L2 | GAAGGACTAAACAAAGG<br>GATGGCAA | 365 | 44 | 57.4 |
| TSWV_L_2_RIGHT | L2 | CCATCGTTTTGGTTTCAG<br>TCCTAGC | | 48 | 58.1 |
| TSWV_L_3_LEFT | L1 | TGCCACCCCTGATAACT<br>ATGTGATAT | 403 | 42.3 | 57.4 |
| TSWV_L_3_RIGHT | L1 | AGTGTTTGCATAATAGTT<br>TCTCACTACTGT | | 33.3 | 56.4 |
| TSWV_L_4_LEFT | L2 | ACTAGCAGCAGGGTTTT<br>GGAGAA | 432 | 47.8 | 58.6 |
| TSWV_L_4_RIGHT | L2 | ACAAGAATTTTGGTACC<br>CTTTAAATTTGTCAG | | 31.3 | 56.6 |
| TSWV_L_5_LEFT | L1 | ACTGGACTAGCAAGTAT<br>AAAGAAAGAAATCC | 458 | 35.5 | 56.6 |
| TSWV_L_5_RIGHT | L1 | AGTCATGGAAAAGTTAG<br>TTTTAGTTTCAGAAAG | | 30.3 | 56.1 |
| TSWV_L_6_LEFT | L2 | ACTTAATCCAAAAACAG<br>CAAATATGGGATTC | 453 | 32.3 | 56.5 |
| TSWV_L_6_RIGHT | L2 | CAGTATTTATATCTATTTC<br>ATCCTCAAGCTCCT | | 33.3 | 56.1 |
| TSWV_L_7_LEFT | L1 | TGATACAACAAAAATGG<br>GAAAGCAGGAG | 408 | 39.3 | 57.8 |
| TSWV_L_7_RIGHT | L1 | ACAGATGTGATCTTGCC<br>TTCCTCT | | 45.8 | 57.9 |
| TSWV_L_8_LEFT | L2 | ACCCAAATGACGATTATT<br>CAAGTATAGACATG | 470 | 34.4 | 56.9 |

| | | | | | |
|---|---|---|---|---|---|
| TSWV_L_8_RIGHT | L2 | CATGTCTTCATCTACTAT<br>ATGCAATGCTATGTA | | 33.3 | 56.4 |
| TSWV_L_9_LEFT | L1 | ATTCTCCAAAGGCTTAAT<br>GGTGGC | 462 | 45.8 | 57.8 |
| TSWV_L_9_RIGHT | L1 | ACAGTTCCTATCATGACA<br>GACGAGAA | | 42.3 | 57.2 |
| TSWV_L_10_LEFT | L2 | CTGCTGAGCCTTTTCAA<br>AACACCT | 398 | 45.8 | 58.2 |
| TSWV_L_10_RIGHT | L2 | ACAACAGGCCTGGCATT<br>TGTG | | 52.4 | 58.8 |
| TSWV_L_11_LEFT | L1 | AGGATGGGAATTTTTGA<br>TTTCATGCGA | 440 | 37 | 57.6 |
| TSWV_L_11_RIGHT | L1 | GGATATATGTCCTCAAAT<br>ATGTTGAAACCTAACTC | | 34.3 | 57 |
| TSWV_L_12_LEFT | L2 | GCTATTTATATGATGCCT<br>AAATCATTGCACAAT | 401 | 30.3 | 56.5 |
| TSWV_L_12_RIGHT | L2 | CCTTTCCAATTTTCTATAT<br>CTTGGATCTTTGC | | 34.4 | 56.5 |
| TSWV_L_13_LEFT | L1 | TCACAATCAAACATCATA<br>AGTACCGATGAA | 394 | 33.3 | 56.6 |
| TSWV_L_13_RIGHT | L1 | AGGTTCATAACAGAATC<br>TAGATCTATTTC | | 31 | 52.7 |
| TSWV_L_14_LEFT | L2 | AGTGGATCAATAACTGT<br>AGGAAAATCTGTAAC | 453 | 34.4 | 56.7 |
| TSWV_L_14_RIGHT | L2 | ACTTATAGAGATAGCTTC<br>CGACGGATC | | 44.4 | 57.1 |
| TSWV_L_15_LEFT | L1 | AAAATGCAGAGAACTAA<br>AACAGACAGAGA | 442 | 34.5 | 56.6 |
| TSWV_L_15_RIGHT | L1 | CATTTTGCCCAAAAGTTC<br>CTTGAGC | | 44 | 57.6 |
| TSWV_L_16_LEFT | L2 | CGGCATCAGATCTTATCA<br>CCTATAAATATGTT | 468 | 34.4 | 56.5 |
| TSWV_L_16_RIGHT | L2 | CAATGCTTCTAAACAAC<br>ATTTCAGGCAA | | 35.7 | 56.9 |
| TSWV_L_17_LEFT | L1 | CACTCCTGTGCAATGAA<br>AGCTTATCA | 408 | 42.3 | 57.5 |
| TSWV_L_17_RIGHT | L1 | AGGACAGCCTTTTCTCA<br>GAAGCA | | 47.8 | 58.5 |

| | | | | | |
|---|---|---|---|---|---|
| TSWV_L_18_LEFT | L2 | TCTAATGTCACTCAGTAT<br>ACATGTTACAATG | 399 | 32.3 | 54.8 |
| TSWV_L_18_RIGHT | L2 | AATCTTCAGACACTGAT<br>GCTTTCTCAAATA | | 33.3 | 56.6 |
| TSWV_L_19_LEFT | L1 | AGCTATTTACAGATGAG<br>ATTCAGAGAG | 467 | 37 | 54 |
| TSWV_L_19_RIGHT | L1 | GCTTGTGTACATGAACA<br>GCTGACT | | 45.8 | 57.2 |
| TSWV_L_20_LEFT | L2 | CTAGTTTAGAAATGGAAT<br>CTGTTCATGACAT | 391 | 32.3 | 55.4 |
| TSWV_L_20_RIGHT | L2 | AGAGCCTTCAACAACAG<br>GTATCCATT | | 42.3 | 58.2 |
| TSWV_L_21_LEFT | L1 | ATGTGTAAATCTAGTGAT<br>CAAGG | 366 | 34.8 | 50.2 |
| TSWV_L_21_RIGHT | L1 | TGCTTTCACTAGTCTTTG<br>ACATTC | | 37.5 | 53.3 |
| TSWV_L_22_LEFT | L2 | TTGGAACAGGTTTAATC<br>ATGGAAGATGT | 364 | 35.7 | 56.8 |
| TSWV_L_22_RIGHT | L2 | TCTGATATGTATACAGCA<br>GTGTCCAGTA | | 39.3 | 56.6 |
| TSWV_L_23_LEFT | L1 | CCTATCCACCATCTACAG<br>TAAAGAA | 319 | 40 | 53.7 |
| TSWV_L_23_RIGHT | L1 | GTTTCTGGATTGTGTTCA<br>ATTCACTG | | 38.5 | 55 |
| TSWV_L_24_LEFT | L2 | CTAGACAGCAAACCTAT<br>ATGGCAG | 365 | 45.8 | 55.1 |
| TSWV_L_24_RIGHT | L2 | CAATATCTCAAACGGTG<br>TTCTC | | 40.9 | 51.4 |
| TSWV_L_25_LEFT | L1 | AGTGATGTAAGATATGT<br>GAGAACTGAAGAAC | 459 | 35.5 | 56.4 |
| TSWV_L_25_RIGHT | L1 | AGGAGGCCTCAAGACTA<br>GAGACT | | 52.2 | 58.5 |
| TSWV_L_26_LEFT | L2 | GAAAACGTGAACTCCGA<br>TGTGTG | 429 | 47.8 | 56.5 |
| TSWV_L_26_RIGHT | L2 | TTGCTTTGTCAACAATCT<br>CTGAAAA | | 32 | 53.9 |
| TSWV_L_27_LEFT | L1 | AAAACTGCAAAAGTGTG<br>GAAGAATATGATAG | 421 | 32.3 | 56.2 |

| | | | | | |
|---|---|---|---|---|---|
| TSWV_L_27_RIGHT | L1 | CCAAATGTGGCATACGT<br>CCTGC | | 54.5 | 58.9 |
| TSWV_L_28_LEFT | L2 | GCTTGTGAAACATGCCA<br>CAAC | 479 | 47.6 | 55.5 |
| TSWV_L_28_RIGHT | L2 | TGGTCTAAAACTGTTCC<br>GCAACAA | | 41.7 | 57.2 |
| TSWV_L_29_LEFT | L1 | ATTCCCGGCAAATACAC<br>TTCTAC | 446 | 43.5 | 55 |
| TSWV_L_29_RIGHT | L1 | TAATCATTGATGTCAGAG<br>TAGGTGTA | | 34.6 | 53.3 |
| TSWV_L_30_LEFT | L2 | TATCGCAAATTTCCTTTC<br>TAGGC | 478 | 39.1 | 53.3 |
| TSWV_L_30_RIGHT | L2 | AGAGCAATCAGGTACAA<br>CTAAAACAT | | 34.6 | 54.7 |

**Supplementary table 6:** NCBI accession numbers and metadata for global TSWV isolates included in phylogenetic tree reconstructions. The names of global isolates were shortened for convenience. For global isolates missing exact collection days or months, samples were assumed to have been collected on the first day of the corresponding month or year.

| TSWV isolate | Collection date | Host species | Location (country/state) | Genomic segment | NCBI accession numbers |
| --- | --- | --- | --- | --- | --- |
| TSWV-Pep1 | 2020-05-20 | Pepper *(Capsicum annuum)* | South Korea | S | LC549181.1 |
| | | | | M | LC549180.1 |
| | | | | L | LC549179.1 |
| TSWV-CAMR1 | 2015-02-01 | *Cichorium intybus* | California (USA) | S | MG593199.1 |
| | | | | M | MG593198.1 |
| | | | | L | MG593197.1 |
| TSWV-TomCA | 2022-01-01 | Tomato *(Solanum lycopersicum)* | California (USA) | S | PP632106.1 |
| | | | | M | PP632105.1 |
| | | | | L | PP632104.1 |
| TSWV-CYCN | 2009-01-01 | Pepper *(Capsicum annuum)* | South Korea | S | HM581939.1 |
| | | | | M | HM581941.1 |
| | | | | L | HM581937.1 |
| TSWV-Let12 | 2010-05-01 | Lettuce *(Lactuca sativa)* | South Korea | S | KC261967.1 |
| | | | | M | KC261966.1 |
| | | | | L | KC261965.1 |
| TSWV-PVR | 2007-01-01 | Pepper (Capsicum annuum) | Spain | S | KP008134.1 |
| | | | | M | KP008133.1 |
| | | | | L | KP008132.1 |
| TSWV-Pujol1 | 2003-01-01 | Tomato *(Solanum lycopersicum)* | Spain | S | KP008131.1 |
| | | | | M | HM015520.1 |
| | | | | L | KP008130.1 |
| TSWV-BasC | 2014-01-01 | Basil (*Ocimum basilicum*) | Washington (USA) | S | KU179515.1 |
| | | | | M | KU179514.1 |
| | | | | L | MH745370.1 |
| TSWV-FERA18 | 2018-01-01 | Tobacco *(Nicotiana tabacum)* | United Kingdom | S | OM112202.1 |
| | | | | M | OM112201.1 |
| | | | | L | OM112200.1 |
| TSWV-BL1 | 2022-01-01 | Tomato | Texas (USA) | S | PP622753.1 |

| | | | | | |
|---|---|---|---|---|---|
| | | (*Solanum lycopersicum*) | | M | PP622752.1 |
| | | | | L | PP622751.1 |
| TSWV-BL2 | 2022-01-01 | Tomato (*Solanum lycopersicum*) | Texas (USA) | S | PP622756.1 |
| | | | | M | PP622755.1 |
| | | | | L | PP622754.1 |
| TSWV-NRB | 2023-01-01 | Pepper (*Capsicum annuum*) | Texas (USA) | S | PP632112.1 |
| | | | | M | PP632111.1 |
| | | | | L | PP632110.1 |
| TSWV-LLN05 | 2005-01-01 | Tomato (*Solanum lycopersicum*) | Spain | S | KP008129.1 |
| | | | | M | FM163373.1 |
| | | | | L | KP008128.1 |
| TSWV-Ran1 | 2021-01-01 | Ranunculus | South Korea | S | LC612599.1 |
| | | | | M | LC612598.1 |
| | | | | L | LC612597.1 |
| TSWV-85DOP | 2022-06-01 | Potato (*Solanum tuberosum*) | Croatia | S | OQ507115.1 |
| | | | | M | OQ507116.1 |
| | | | | L | OQ507117.1 |
| TSWV-YNHS | 2018-01-01 | Peanut (*Arachis hypogaea*) | China | S | MN365037.1 |
| | | | | M | MN365035.1 |
| | | | | L | MN365036.1 |
| TSWV-AgS1 | 2021-01-01 | *Agapanthus praecox* | South Africa | S | OP921763.1 |
| | | | | M | OP921762.1 |
| | | | | L | OP921761.1 |
| TSWV-Nto | 2019-02-01 | Tobacco (*Nicotiana tabacum*) | South Africa | S | OL471721.1 |
| | | | | M | OL471716.1 |
| | | | | L | OL471723.1 |
